# 3D-SC-EG Profiler: integration of 3D chromatin and single-cell epigenomic profiles to define sub-population specific enhancer-gene regulatory interactions

**DOI:** 10.64898/2026.12.21.775735

**Authors:** Giulia Graziano, Elisa Salviato, Francesca M Buffa, Francesco Ferrari

## Abstract

Enhancers are distal non-coding regulatory elements whose context-specific activation is essential for establishing cell identity. Their activity is constrained by the three-dimensional (3D) organization of chromatin, which enables communication between enhancers and distant target genes. Although single-cell epigenomic technologies enable high-resolution mapping of enhancer activity across cellular sub-populations, two related challenges remain: robustly identifying which enhancer-gene pairs are functionally coupled and resolving the subpopulations in which these regulatory relationships are preferentially active.

Here, we present 3D-SC-EG Profiler, a computational framework integrating 3D chromatin architecture with single-cell chromatin accessibility to address these complementary tasks. First, a supervised machine-learning model combines hierarchical chromatin contacts, genomic distance, and enhancer-promoter co-accessibility to learn generalizable principles of enhancer-gene pairing and identify functionally plausible interactions across cell types. Second, population-resolved accessibility patterns predicted interactions with preferential regulatory activity in specific cellular subpopulations.

Benchmarking demonstrates improved enhancer-gene pairing across complementary sources of regulatory evidence, alongside recovering of biologically coherent patterns of chromatin organization and lineage-associated regulatory activity. Application of the framework across distinct cellular contexts illustrates how its cell-resolved component can leverage cell-to-cell variation in chromatin accessibility to reveal context-dependent patterns of enhancer activity and target-gene association, providing a finer-grained view of regulatory programs beyond population-level aggregation.

**GRAPHICAL ABSTRACT:** 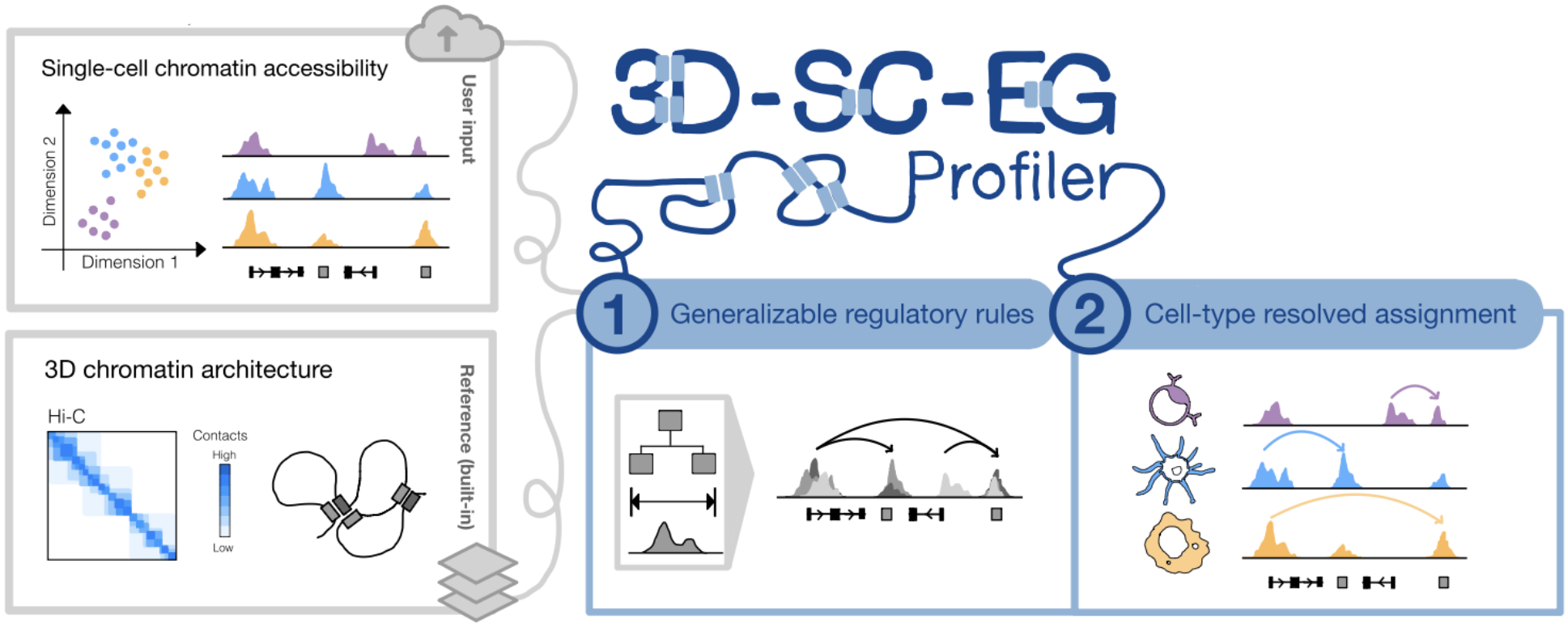

## INTRODUCTION

Enhancers are distal non-coding regulatory elements that play a central role in the control of gene expression by recruiting transcription factors (TFs) and associated regulatory complexes that cooperate to initiate transcription[1]. Their regulatory activity is strongly influenced by the three-dimensional (3D) organization of chromatin, which enables physical communication between enhancers and their target gene promoters through chromatin looping, therby dictating the transcriptional activity of specific genes [2]. In this way, chromatin architecture provides the structural framework within which transcriptional programs are coordinated in a context-dependent manner.

At the megabase scale, interphase chromosomes are organized into hierarchical chromatin domains and compartments that constrain these long-range regulatory interactions [2–5]. Among these structures, topologically associating domains (TADs) emerge through loop extrusion mechanisms mediated by cohesin and bounded by architectural proteins such as CTCF [6–9]. By restricting the spatial range of enhancer-promoter communication, TAD organization defines the regulatory landscape within which distal enhancers can interact with their target genes[7, 10]. Consequently, enhancer-gene regulation is shaped not only by linear genomic distance, but also by chromatin topology.

This regulatory complexity is further amplified by the strong context dependency of enhancer activity. Enhancers are major epigenetic determinants of cell identity, as their activation is often highly specific to individual cell types and cellular states, frequently more so than gene expression itself [11]. The same gene can be regulated by distinct enhancers across tissues, developmental stages, or activation states, while multiple enhancers can cooperate to modulate the transcriptional output of the same target gene depending on the cellular context [1]. Together, these properties highlight the dynamic and combinatorial nature of enhancer-mediated transcriptional control at the epigenetic level.

Reconstructing enhancer-target gene (ETG) regulatory networks is therefore essential for understanding the regulatory logic underlying cellular identity and function. However, the dynamic and context-dependent nature of enhancer regulation makes their accurate reconstruction intrinsically challenging across complex biological systems. This challenge therefore comprises two related but distinct tasks: identifying enhancer-gene pairs with the potential for functional coupling and determining the cellular context in which those relationships are preferentially active.

Single-cell technologies including single-cell RNA-seq (scRNA-seq) and single-cell ATAC-seq (scATAC-seq), have enabled the characterization of transcriptional and epigenomic heterogeneity at unprecedented resolution [12]. By resolving regulatory variation across individual cells, these approaches provide a granular perspective that is often obscured in bulk genomic measurements. This resolution offers the potential not only to infer ETG relationships, but also to characterize how their regulatory activity varies across cellular populations and states. However, the sparsity and high dimensionality of single-cell data substantially complicate both the inference of ETG interactions and the resolution of their cellular specificity. Currently available approaches rely primarily on co-accessibility or coordinated activity patterns inferred directly from single-cell profiles [13–15].

Although these methods capture important aspects of regulatory coordination, they generally make limited use of the three-dimensional organization of chromatin, despite its central role in constraining enhancer-promoter communication. This limitation partly reflects the scarce availability of high-resolution and cell-type-matched chromatin interaction maps in single-cell settings. Nevertheless, recent studies both in bulk and single-cell genomics have shown that reference compendia of Hi-C dataset can provide informative priors for enhancer-gene inference across biological contexts, supporting the key idea that topological features of genome organization remain sufficiently conserved to retain predictive value across systems [15–17]. Integrating these transferable structural features with cell-resolved accessibility information may therefore provide a means to address both the identification of plausible enhancer-gene relationship and the characterization of their context-specific-activity.

Building on this rationale, we developed the 3D Single-Cell Enhancer-Gene (3D-SC-EG) Profiler, a computational framework designed to address these two complementary tasks by integrating multiscale features of 3D genome organization with single-cell chromatin accessibility profiles. First, a supervised machine-learning strategy learns generalizable enhancer-gene regulatory relationships to identify functionally plausible interactions. Second, cell-resolved accessibility patterns are used to characterize the cellular contexts in which the predicted interactions show preferential regulatory activity. By integrating transferable regulatory principles with context-specific chromatin activity, 3D-SC-EG Profiler provides a flexible framework for studying cell-context-specific regulatory programs in complex cellular systems.

## MATERIAL AND METHODS

### Single-cell data preprocessing and cell type characterization

For model development we used a publicly available single-cell multiome dataset of human peripheral blood mononuclear cells (PBMCs) generated using the Chromium Single Cell Multiome ATAC + Gene Expression platform (10x Genomics) as the model development dataset for our framework. The dataset provides matched chromatin accessibility (scATAC-seq) and transcriptomic (scRNA-seq) profiles measured in the same cells, from a healthy donor. The dataset was retrieved from the 10x Genomics public repository (https://www.10xgenomics.com/datasets/pbmc-from-a-healthy-donor-granulocytes-removed-through-cell-sorting-10-k-1-standard-2-0-0).

Sequencing reads were preprocessed using the CellRanger ARC v2.0.0 pipeline, which produced two count matrices: a peak-by-cell chromatin accessibility matrix derived from the scATAC-seq experiment and a gene-by-cell expression matrix derived from the scRNA-seq experiment. In our framework, chromatin accessibility profiles represent the primary input for the 3D-SC-EG Profiler, while transcriptomic profiles were used as an orthogonal reference to support cell type interpretation. Downstream analyses were performed in R (version 4.0.3) using the Seurat (version 4.3.0.1), Signac (version 1.10.0), sctransform (version 0.3.5) packages, with data stored and processed as Seurat objects (version 4.1.3).

The initial dataset contained 11,849 cells, 26,341 genes, and 143,887 chromatin accessibility peaks. Quality control filtering was applied independently to the two modalities. For the scATAC-seq data, cells with TSS enrichment <3, nucleosome signal >1.5, or blacklist fraction >0.02, were excluded. For the scRNA-seq data, cells containing fewer than 200 detected genes, with total RNA counts lower than 3,000 or higher than 40,000, or mitochondrial transcript fractions greater than 25%, were removed. After modality-specific filtering, the scRNA-seq and scATAC-seq datasets were restricted to shared cell barcodes, resulting in a final dataset of 9,847 cells, with 16,408 genes, in the transcriptomic matrix and 143,883 peaks in the chromatin accessibility matrix.

Chromatin accessibility profiles were then used to define cellular populations. The scATAC-seq matrix was processed using TF-IDF normalization [18] followed by latent semantic indexing (LSI) dimensionality reduction. A nearest-neighbour graph was constructed using the LSI components (dimensions 2-30), excluding the first component which captures sequencing depth, and clusters were defined using the shared nearest neighbour (SNN) algorithm with a resolution of 0.6. Cell identities were inferred from promoter accessibility patterns of well-established PBMC marker genes.

In parallel, the scRNA-seq data were analyzed to provide an independent transcriptional reference. Gene expression counts were normalized and variance-stabilized using SCTransform, followed by dimensionality reduction using PCA and UMAP, and clustering using the SNN graph-based algorithm (resolution=0.6). Cell type identities were assigned using the same set of PBMC markers used for scATAC-seq data, and the resulting transcriptional profiles were used to compare and validate the chromatin accessibility-based cell populations.

Clusters containing fewer than 100 cells were excluded from downstream analyses to ensure robust representation of the cell populations. Unless otherwise specified, all analyses were performed using default parameters of the corresponding functions.

### Independent validation dataset (PBMC and BMMC)

To independently evaluate the generalizability of the framework, we used a publicly available single-cell chromatin accessibility dataset comprising human peripheral blood mononuclear cells (PBMSs) and bone marrow mononuclear cells (BMMCs) from healthy donors generated by the Granja et al. [19]. The processed chromatin accessibility object distributed by the authors was retrieved from the public repository accompanying the original publication, whereas the corresponding fragment files were obtained from the Gene Expression Omnibus (GEO, accession GSE139369). Whenever applicable, data were processed using the same computational framework adopted for the model development dataset.

The processed dataset consisted of a peak-by-cell chromatin accessibility matrix together with cell-level annotations, low-dimensional embeddings, and fragments files. Because the original data were aligned to the hg19 reference genome, genomic coordinates were converted to hg38 using the liftOver Bioconductor package (version 1.30.0). Peaks mapping to multiple genomic locations or generating overlapping intervals after coordinate conversion, were removed, resulting in a final reference set of 450,439 chromatin accessibility peaks. A Seurat/Signac object was reconstructed while preserving the published latent semantic indexing (LSI) and UMAP embeddings together with fragments information.

Cell annotations provided in the original study were harmonized into broader immune populations to ensure consistency with the model development dataset. In addition to the major PBMC populations, this independent resource also includes multiple hematopoietic progenitor and differentiation states, allowing evaluation of the framework across a broader spectrum of immune cell identities. Specifically, closely related cell states were grouped into common lineage categories, including B cells, CD4 T cells, CD8 T cells, NK cells, CD14 monocytes, conventional dendritic cells (cDCs), plasmacytoid dendritic cells (pDCs), common lymphoid progenitors (CLPs), common myeloid progenitors/lymphoid-primed multipotent progenitors (CMP/LMPPs), granulocyte–monocyte progenitors (GMPs), neutrophil progenitors, erythroid cells, basophils, hematopoietic stem cells (HSCs), and Pre-B cells. Cells annotated as Unknown were excluded from downstream analyses, resulting in a final dataset of 33,819 cells.

For downstream validation analyses, the reconstructed object was further separated into PBMC (7,831 cells) and BMMC (25,957 cells) subsets according to sample origin while preserving the common annotation framework.

### Definition of the reference set of enhancer and gene promoter regions

To ensure a consistent definition of regulatory regions across all datasets analyzed in this study, gene annotations for the hg38 reference genome were obtained from the RefSeq annotation database (https://hgdownload.soe.ucsc.edu/goldenPath/hg38/bigZips/genes/hg38.refGene.gtf.gz) and used to annotate chromatin accessibility peaks derived from the final scATAC-seq peak-by-cell matrices following dataset-specific preprocessing. Annotation was performed in R (version 4.3.0) using the GenomicFeatures (version 1.52.1) and GenomicRanges (version 1.52.0), while the RefSeq file was loaded using the import package (version 1.21.1).

Chromatin accessibility peaks were first classified based on their genomic location relative to annotated transcription start sites (TSS) of protein-coding genes. Peaks overlapping regions spanning 1.5 kb upstream to 0.5 kb downstream of the TSS were annotated as promoter-associated. When multiple peaks overlapped the promoter region of the same gene, the peak closest to the annotated TSS was retained, ensuring a unique promoter assignment for each gene. The remaining peaks were filtered to exclude those overlapping annotated exon regions or falling within the proximal window around the TSS (3.5 kb upstream to 1.5 downstream), thereby removing regions with ambiguous regulatory assignment or limited interpretability in downstream analyses. Peaks not overlapping any of these regions, and not annotated as promoters, were classified as putative distal regulatory elements, hereafter referred to as enhancers.

Following this classification, chromatin accessibility profiles were represented as matrices of regulatory elements (promoter and enhancers) by cells. For the model development dataset, this resulted in 133,548 regulatory elements (12,403 promoters and 121,145 enhancers), whereas for the independent validation dataset 450,223 regulatory elements (14,795 promoters and 377,697 enhancers) were obtained. These annotated regulatory elements were used in downstream analyses.

### Hi-C data processing and TAD identification

We curated a compendium of 37 publicly available HiC-dataset, including cell lines, primary tissues, and sorted peripheral blood mononuclear cell (PBMC) populations. The compendium was designed to include both immune cell types matching those profiled in the single-cell multiome data and a broader collection of tissue to capture tissue-independent features of 3D genome organization.

All datasets were uniformly reprocessed starting from raw sequencing data to ensure consistency across experiments. Corresponding FASTQ files were retrieved from NIH SRA repository, and detailed information on dataset accessions, replicates, and data sources is provided in Supplementary Table 1).

Sequencing reads were processed using the HiC-Pro pipeline (v3.1.0)[20]. Technical replicates were merged at the FASTQ level, while biological replicates were merged after processing. Reads were aligned to the hg38 reference genome using a two-step strategy, involving initial end-to-end alignment followed by trimming of ligation junctions and re-alignment. Fragment assignment and standard filtering steps were then applied, including removal for PCR artifacts, singleton reads, and multi-mapped reads. After excluding reads mapping to chromosome Y, non-canonical chromosome, or mitochondrial DNA contact maps were generated at 10 kb resolution and normalized using iterative correction (ICE) implemented in cooler (v0.8.11) [21].

Topologically associating domains (TADs) were identified for each chromosome and dataset in R (version 4.2.3) using a local formulation (LSD) of the directional index (DI) [22], as implemented in HiCBricks (v1.16.0) package [23]. In this framework, the LSD is computed over genomic windows that define the span of upstream and downstream interactions considered for each locus. TAD boundaries were inferred from local changes in the LSD profile. To capture TAD structures at multiple scales, TADs were called using a range of window sizes *W* = [5,10,20,50], generating a hierarchical representation of chromatin domains for each dataset.

### Hierarchical Contact Score and candidate pairs

To integrate 3D genome organization into the analysis, we computed a Hierarchical Contact (HC) score to quantify the spatial proximity between enhancer-promoter (EP) pairs. This score, previously introduced in our earlier work for bulk data[17], is here applied in its original definition to all possible EP pairs defined on annotated regulatory elements derived from the co-accessibility matrix.

In this framework, the input consists of the set of EP pairs together with one or more sets of TADs identified at multiple genomic scales. To this end, we leverage the compendium of 37 uniformly processed HiC-datasets described above, enabling the estimation of chromatin spatial organization across diverse cell types and tissue facilitating the application of the method in different biological contexts.

The HC scores is defined based on a collection *H* = 37 of Hi-C contact maps, each associated with a set of TADs identified at multiple scales. For each dataset *k* ∈ *H* and each window size *w* ∈ *W* = [5,10,20,50], we considered the corresponding set of TADs *TAD_k_*(*w*).

Given a set EP pairs indexed by *i*, we defined for each dataset *k* and scale *w* the indicator function:

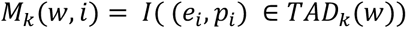

where *e_i_* and *p_i_* denote the enhancer and promoter associated with pair *i*, respectively.

To account for the hierarchical organization of chromatin domains, contributions from different scales were weighted using:

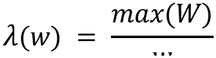

Assigning higher weight to finer-scale TADs. For each dataset k, a multi-scale contact score was computed as:

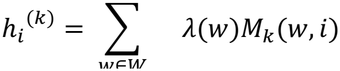

The final hierarchical contact score for each EP pair i was obtained by aggregating across all Hi-C datasets:

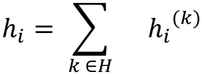

Each score *h_i_* captures the consistency of spatial co-localization of the corresponding enhancer-promoter pair across multiple TAD scales and across diver cell types and tissues.

EP pairs with *h_i_* < *N*, where *N* is the total number of Hi-C datasets considered, were excluded. This threshold does not require enhancer–promoter pairs to be supported in every dataset, nor does it impose a minimum number of supporting datasets; rather, it excludes pairs with insufficient cumulative evidence across the compendium to support a robust spatial association. In addition, EP pairs separated by more than 1 Mb were discarded, in line with commonly adopted thresholds in the literature, to restrict the analysis to proximal regulatory interactions.

The resulting number of candidate EP pairs was 1,025,308 for the model development dataset and 3,815,441 and 3,814,172 for the independent BMMC and PBMC dataset, respectively.

### Enhancer-promoter synchronization analysis

To quantify coordinated regulatory activity, we computed the Pearson correlation coefficient between enhancer and promoter elements across cells. The method uses a regulatory element-by-cell accessibility matrix, together with a low-dimensional embedding of the cells.

Chromatin accessibility profiles were represented as a binary matrix, where each entry indicated the presence or absence of accessibility for a given element in each cell. This binarization reduces the impact of coverage variability and technical noise, providing a more robust measure of co-accessibility. To mitigate the sparsity inherent to single-cell chromatin accessibility data, correlation analysis was performed in aggregated cell profiles, following a strategy inspired by Cicero [14].

Cell aggregation was based on proximity in the low-dimensional embedding. At each iteration, a cell was randomly selected, its *K*-nearest neighbours (KNN) were identified, and the corresponding group of cells was aggregated by summing accessibility values across elements of all cells within the group. Subsequent candidate cells were considered only if the overlap between their neighborhood and those of previously selected groups was below a predefined threshold (*th* = 0.7), thereby limiting redundancy across aggregated groups. This procedure was repeated iteratively until no additional groups could be generated, either because all cells had been assigned or because a maximum of 5,000 iterations was reached.

The resulting aggregated accessibility profiles were normalized by library size and log-transformed using a natural logarithm after adding a pseudocount of one, yielding a regulatory element-by-aggregated cell matrix. The Pearson correlation coefficient was computed between enhancer and promoter accessibility across aggregated cells for each candidate pair.

In this study, the low-dimensional embedding used for cell aggregation corresponded to the UMAP representation derived from scATAC-seq data and used for cell clustering. For the model development dataset, 9,847 cells were aggregated into 918 pseudo-bulk profiles, whereas 25,957 and 7,831 cells from the independent BMMC and PBMC datasets were aggregated into 2,313 and 803 pseudo-bulk profiles, respectively.

### Reference-supported regulatory interactions

To define reference-supported regulatory interactions for downstream supervised analyses, we considered two biologically matched and complementary sources of evidence from the literature: promoter capture Hi-C (pcHi-C) datasets from immune cell populations [24] and expression quantitative trait loci (eQTL) data [25]. A conservative labeling strategy was adopted based on two criteria. First, only associations with either strong evidence or consistently low support were retained, while intermediate-confidence interactions were excluded. Second, pcHi-C datasets were used as the primary source of reference interactions for supervised model training owing to the substantially larger number of high-confidence interactions identified across immune cell populations, whereas eQTL data were used as an orthogonal source of functional evidence to refine the definition of unsupported interactions and reduce the inclusion of potentially functional regulatory pairs within the unsupported class.

For the pcHi-C datasets, we downloaded precomputed interaction calls and associated scores for nine immune cell populations from the original study (Supplementary Table 2). Because the original datasets were aligned to the hg19 reference genome, genomic coordinates were converted to hg38 using the UCSC LiftOver tool (downloaded on December 20, 2023 from the UCSC website: https://hgdownload.soe.ucsc.edu/admin/exe/linux.x86_64/) together with the corresponding files (https://hgdownload.soe.ucsc.edu/gbdb/hg19/liftOver/). Initial filtering retained only intra-chromosomal interactions spanning less than 1 Mb. Pairs with CHiCAGO scores greater than 5 were considered supported interactions, following the threshold recommended in the original CHiCAGO framework [26], whereas pairs with scores lower than 1 were considered negative interactions, thereby excluding intermediate-confidence associations. Labelled pairs from all immune cell populations were subsequently merged into a unified reference compendium and interactions classified as positive in at least one cell type were retained as positive interactions, whereas pairs consistently classified as low-scoring across all datasets were retained as negative interactions.

As an orthogonal source of regulatory evidence, we considered eQTL data from the GTEx consortium for whole blood cells (files: GTEx_Analysis_v8.metasoft.txt.gz, Whole_Blood.v8.egenes.txt.gz).Significant variant-gene associations identified from the GTEx eGenes annotation (q-value≤0.05) were considered supported interactions, whereas variant-gene pairs with nominal p-value≥0.5 were considered unsupported interactions. Intermediated-significance associations were intentionally excluded to avoid ambiguous interactions within the gray zone of statistical significance. Interactions separated by more than 1Mb were removed consistently with the genomic distance constraints adopted throughout the framework.

For both pcHi-C and eQTL datasets, reference interactions (bait-other end pairs in pcHi-C and variant-gene associations in eQTL data) were mapped to the reference set of enhancer and promoter regions derived from the corresponding single-cell dataset, and only pairs for which both regulatory elements were represented in the corresponding annotation sets were retained.

For the model development dataset, the resulting filtered compendium consisted of 84,536 supported and 720,743 unsupported enhancer-promoter pairs, including 96 interactions independently validated by both pcHi-C and eQTL support. These reference-supported interactions were subsequently used to assign binary labels for downstream supervised model training and validation.

### Extreme gradient boosting model (XGBoost)

To predict functional enhancer-promoter (EP) interactions, we implemented a supervised machine learning framework based on Extreme Gradient Boosting (XGBoost) [27]. XGBoost is a gradient boosting algorithm that builds an ensemble of decision trees sequentially, where each tree is trained to improve the predictions of the previous ensemble by minimizing a regularized objective function.

To improve predictive robustness and ensure stable model generalization across heterogeneous genomic data, we incorporated in the training framework several methodological components, including balanced sampling to address class imbalance, cross-validation for hyperparameter optimization, and an ensemble strategy based on repeated resampling of the training data.

The overall training procedure consists of the following steps:

#### i) Construction of the labeled dataset and partitioning

Candidate EP pairs are represented by feature vectors describing genomic properties associated with regulatory coupling and are assigned binary interaction labels derived from the reference-supported interaction sets. The labeled dataset is randomly partitioned into training, and validation sets while preserving the natural class imbalance between positive and negative interactions, ensuring an unbiased evaluation of model performance;

#### ii) Balanced sampling of the training data

Balanced subsets of positive and negative interactions are repeatedly sampled from the training dataset during model optimization, mitigating the strong class imbalance typical of regulatory interaction datasets;

#### iii) Model training and hyperparameter optimization

For each sampled dataset, an XGBoost model is trained, and hyperparameters are optimized using K-fold cross-validation, allowing robust parameter selection while reducing the risk of overfitting;

#### iv) Ensemble prediction

Multiple models trained on independently sampled datasets are combined to generate final interaction probabilities through ensemble averaging, improving stability and robustness to sampling variability.

The following sections provide a formal mathematical formulation of the training procedure, detailing the sampling strategy, model optimization framework, and ensemble prediction scheme. The composition of the labeled dataset used for model training and validation is summarized in Supplementary Table 3.

### Construction of the labeled dataset and partitioning

Candidate enhancer-promoter (EP) pairs were represented as features vectors describing genomic properties associated with regulatory coupling and assigned binary interaction labels derived from the reference-supported interaction sets described above. Formally, labeled dataset is represented as:

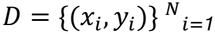

where *x_i_* ∈ *R^p^* denotes the feature vector associated with the *i*-th enhancer-promoter pair and *y_i_* ∈ {*0*,*1*} represents whether the corresponding pair is supported or not supported by the reference interaction datasets. The cardinality of the dataset is therefore |*D*| = *N*, i.e., the total number of pairs. In our framework, each feature vector describe:

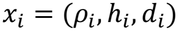

where *ρ_i_* denotes the correlation of chromatin accessibility between enhancer and promoter, *h_i_* represents the chromatin contact score derived from the Hi-C compendium, and *d_i_* denotes the genomic distance between enhancer and promoter. The distance and contact score were log10-transformed and standardized across pairs to ensure comparable feature scales during training. The dataset *D* is partitioned into training set *D_T_* and validation set *D_V_* where the validation dataset represents 10% of the labeled pairs and is used exclusively for performance evaluation.

#### Balanced sampling of the training data

Regulatory interaction datasets typically exhibit strong class imbalance. Let *D_T_*^+^ e *D_T_*^−^ denote the sets of positive and negative interactions in the training dataset. In practice:

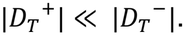

To mitigate this imbalance during model training, we generate balanced training subsets through repeated random sampling. For each training iteration *b* = 1,…, *B*, with *B* = 100, we construct a dataset

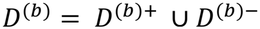

where positive and negative samples are drawn from *D_T_* such that:

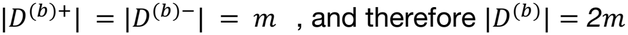

This balanced sampling strategy ensures that both classes contribute equally to the optimization process while introducing variability across sampled training datasets.

The number of sampled positive is chosen such that

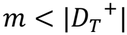

allowing different subsets of positive interactions to be selected across iterations and introducing variability in the training data.

#### Model training and hyperparameter optimization

The XGBoost classifier learns a predictive function

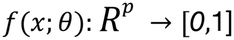

where *x* denotes the feature vector associated with a candidate EP pair and *θ* ∈ *Θ* represents the set of model hyperparameters optimized during training. The function *f*(*x*; *θ*) outputs the predicted probability that a pair corresponds to a functional regulatory interaction.

In gradient boosting models such as XGBoost, the predictive function is constructed as an additive ensemble of decision trees,

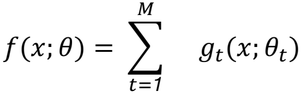

where *g_t_* denotes the *t*-th decision tree and *M* is the number of trees in the boosted ensemble. In our implementation, the maximum number of boosting iterations was set to *M* = 5000, with early stopping applied if the evaluation metric did not improve for 10 consecutive rounds.

For each sampled dataset *D*^(*b*)^, hyperparameters are optimized using *K*-fold cross-validation, with *K* = 10. The dataset *D*^(*b*)^ is partitioned into *K* folds,

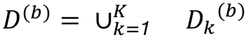

and for each fold *k*, the model is trained on the complementary subset

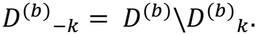

Let *Θ* denotes the space of candidate hyperparameter configurations explored during model optimization. The parameters search space was defined through a grid search over combinations of the parameters

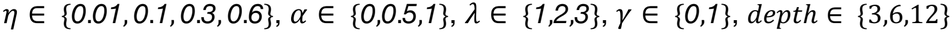

So that *Θ* = *η* × *α* × *λ* × γ × *depth*, where each symbol denotes the discrete set of tested values for the corresponding parameters. The resulting searching space contained |*Θ*| = 216 candidate hyperparameter configurations evaluated during cross-validation.

The optimal parameter set for iteration *b* was defined as:

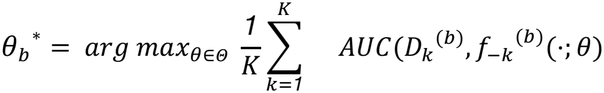

where *K* denotes the number of cross-validation folds, *D*^(*b*)^*_k_* is the validation subset corresponding to fold fold *k* of the *b* iteration, and *f*_–*k*_^(*b*)^(⋅; *θ*) represents the model trained on the remaining folds *D*^(*b*)^_–*k*_ using hyperparameters *θ*. Cross-validation was also used to determine the optimal number of boosting iterations *r_b_* for the sampled dataset *D*^(*b*)^, with *r_b_* ≤ *M*.

Using the selected hyperparameters *θ_b_*^∗^, a final model is trained on the full sampled dataset *D*^(*b*)^ using *r_b_* boosting iterations, yielding the predictive function

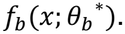

Repeating this procedure for *b* = 1,…, *B* produced an ensemble of models

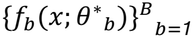

#### Ensemble prediction

The final predicted probability of regulatory interaction for enhancer-promoter pair *i* is obtained by aggregating predictions across the ensemble of models:

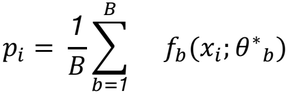

where *B* = 100 denotes the number of trained models in the ensemble. Averaging predictions across independently trained models reduces sensitivity to fluctuations in the training data and improves the stability and generalizability of predicted enhancer-promoter interactions.

#### Implementation

The machine learning framework was implemented in R using the XGBoost package (version 1.7.7.1). Model training and cross-validation were performed using the xgb.cv and xgb.train functions with the gbtree booster. Cross-validation was executed in parallel to improve computational efficiency. Feature importance was evaluated using the xgb.importance function. Model performance was assessed by computing receiver operating characteristic (ROC) curves and the area under the curve (AUC). ROC comparisons were performed using the roc.test function from the pROC package (version 1.18.5).

### EP specificity identification

For each candidate enhancer-gene pair and for each cell population (or cluster), we quantified regulatory specificity using three complementary observed-to-expected (*OE*) metrics derived from binary enhancer and promoter accessibility states. Enhancer activity (*E*^+^) and promoter activity (*P*^+^) were defined by thresholding normalized accessibility values (*t* = 0.5), and all quantities were evaluated independently within each population.

For a given enhancer-gene-population triplet, we summarized the joint distribution of enhancer and promoter activity using the following contingency table:

- *a* = |*E*^+^ ∩ *P*^+^| : cells in which both enhancer and promoter are active
- *b* = |*E*^+^ ∩ *P*^−^|: cells in which the enhancer is active and the promoter inactive
- *c* = |*E*^−^ ∩ *P*^+^| : cells in which the enhancer is inactive and the promoter active
- *d* = |*E*^−^ ∩ *P*^−^| : cells in which both are inactive

Let *n* = *a* + *b* + *c* + *d* denotes the number of cells in the population, and *N* the total number of cells across all populations.

To ensure coherent estimation and statistical testing, observed-to-expected scores were computed as ratios of smoothed probability estimates, while statistical significance was assessed using raw contingency tables. A small pseudocount (*α* = 0.5) was added to stabilize probability estimates, whereas one-sided Fisher exact tests were performed on unsmoothed counts to assess enrichment (*OE* ≥ 1). In this way, observed-to-expected scores are interpreted as effect sizes, and p-values are used as confidence annotations without biasing statistical inference.

#### Population enrichment

Population enrichment quantifies whether enhancer-gene co-activity is overrepresented in each population relative to the entire dataset. In probabilistic terms, it compares the conditional probability of joint enhancer-promoter activity within a population to the marginal probability observed across all cells:

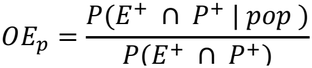

Empirically, this quantity is estimated as:

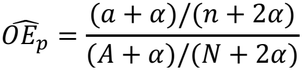

Where *A* = ∑_*g*_ *a_g_* is the total number of co-active cells across all populations.

#### Conditional Regulatory Enrichment

It captures whether enhancer activity is informative of gene activation within a population. Formally, it is defined as the ratio of conditional probabilities:

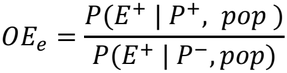

Using the contingency table notation, this quantity is estimated as:

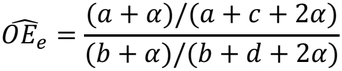

#### Enhancer-Normalized Gene Preference

This metrics quantified weather a candidate gene *G* shows stronger regulatory coupling with enhancer *E* then the other candidate target genes of the same enhancer within the same cell population. For each enhancer-gene pair, *OE_e_*(*E*, *G*) was normalized by the median *OE_e_* calculated across all candidate target genes of enhancer *E*:

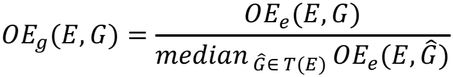

where *T*(*E*) denotes the set of candidate target genes for enhancer E. Thus, *OE*_*g*_ = 1 indicates that the enhancer-gene coupling is equal to the typical coupling observed for that enhancer, whereas *OE*_*g*_ > 1 indicates preferential association with gene *G*. Computationally this normalization can equivalently be expressed by centering the log-transformed *OE_e_* values them back to the original scale.

For *OE_p_* and *OE_e_*, one-sided p-values testing enrichment (*OE* ≥ 1) were computed using Fisher’s exact test on the corresponding raw contingency tables. These p-values were used as confidence annotations rather than as primary decision criteria, allowing observed-to-expected scores to be interpreted as effect size while avoiding overly conservative multiple-testing corrections in sparse single-cell data.

### Comparison with CICERO, ArchR and MultiMap

To benchmark our 3D-SC-EG Profiler method against other algorithms, we compared it with state-of-the-art methods such as CICERO, ArchR and MultiMap [28, 29]. For the CICERO analysis (version 1.12.0), we run the *run_cicero* function on the previously filtered and annotated scATACseq to infer enhancer-gene links. The algorithm assigned to each predicted link a co-assessibility score which defines the ‘degree’ of interactions. These links were then stored in .rds data files separately for each chromosome. For ArchR, we considered both the scRNA-seq and scATAC-seq experiments. ArchR offers two approaches for enhancer-promoter (EP) inference:

I. Co-accessibility between peaks: defined as the correlation in accessibility between two peaks across many single cells.
II. Peak-to-gene-linkage: leverages integrated scRNA-seq data to search for correlations between peak accessibility and gene expression.

We opted for the second approach, as the authors of ArchR consider it more relevant to gene regulatory interactions. We used the addPeak2GeneLinks function (version 1.0.2) to compute the peak-to-gene linkage and saved the output in a RDS object.

In addition, we used scMultiMap, which leverages a joint latent space to integrate multi-omic data and refine enhancer-gene associations. Gene-peak pairs were first compiled from correlation-based analyses. Only genes present in the RNA assay were retained to guarantee compatibility across modalities.

The integration was performed using the scMultiMap function, specifying RNA and ATAC as gene and peak assays, respectively. This approach constructs a shared low-dimensional embedding by combining modality-specific neighborhood graphs while incorporating gene-peak links as prior constraints. As a result, chromatin accessibility information is aligned with transcriptional profiles, enabling the identification of putative enhancer-gene interactions within a unified framework

The predictions obtained with Cicero, ArchR and MultiMap were validated using the same validation set on which we validated the xgb model. First, we retrieved the information of PCHi-C and eQTLs pairs contained in the validation set. We then overlapped these pairs with the cicero predictions, followed by the ArchR and MultiMap predictions. The overlapping pairs were used to compute the ROC curves, using co-accessibility (for Cicero), correlation (for ArchR) and adjusted pvalue (for MultiMap) as predictors. The performances of these three tools were compared in terms of accuracy, AUC, false positive rate (FPR), and true positive rate (TPR) with the performance of the extreme gradient boosting model.

## RESULTS

### The 3D-SC-EG Profiler framework

The 3D Single-Cell Enhancer-Gene (3D-SC-EG Profiler) predicts enhancer-gene interactions by integrating single-cell ATAC-seq profiles with multiscale features of chromatin 3D architecture within a supervised machine-learning framework coupled with population-specific regulatory activity modeling (Figure 1). The method combines complementary chromatin-derived features, including genomic distance, chromatin topology, and enhancer-promoter co-accessibility, to simultaneously learn generalizable enhancer-gene regulatory relationships and resolve their population-specific activity across cellular contexts. Building on principles previously developed for bulk epigenomic datasets [17, 30], the framework extends regulatory inference to the complexity and sparsity of single-cell chromatin accessibility data.

**Figure 1.**
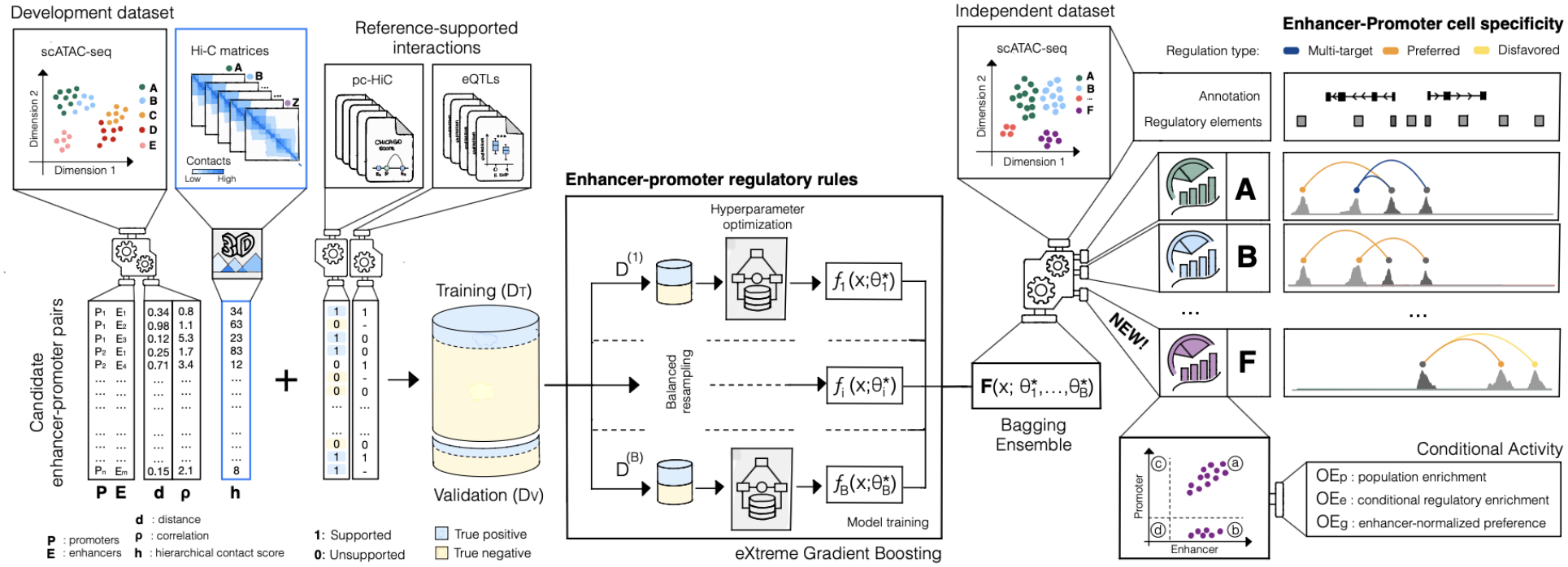
3D-SC-EG Profiler method. Schematic overview of 3D-SC-EG Profiler workflow. The main input data are scATAC experiments covering multiple cell types or sub-populations, and a compendium of Hi-C datasets. The quantitative features derived from these data are processed with a machine learning classifier based on extreme gradient boosting, taking as additional input a reference set of TP and TN enhancers-promoter interactions: in our implementation this is based on eQTL and PCHiC datasets. The analysis output is a list of predicted regulatory interactions (EP pairs), that can be further classified as cell-type or sub-population specific based on scATAC.

To meet these objectives, 3D-SC-EG Profiler is organized around three connected components, each addressing a specific biological and computational challenge inherent to regulatory inference at the single-cell level.

#### (i) Integration of multiscale 3D chromatin architecture through the HC score

Enhancer-promoter communication is constrained by the folding of the genome into Topologically Associating Domains (TADs), which define the 3D space within which distal regulatory interactions occur. To model these structural constraints, we constructed a multiscale structural compendium by aggregating TADs identified at multiple resolutions across 37 Hi-C datasets spanning diverse biological contexts (Supplementary Table 1) [28, 29, 31–36]. From this compendium, we derived the Hierarchical Contact (HC) score, which quantifies the consistency of enhancer-promoter co-localization across chromatin domains and resolutions. By leveraging the relative robustness and partial conservation of TAD boundaries, the HC score provides a transferable and biologically grounded proxy for 3D structural compatibility even in the absence of cell-type-matched Hi-C data.

#### (ii) A supervised model that learns generalizable regulatory rules

We formulated enhancer-gene predictions as a supervised learning task (Figure 1) using eXtreme Gradient Boosting (XGBoost)[27], integrating three complementary chromatin-derived features: linear genomic distance, the HC score, and enhancer-promoter co-accessibility estimated from aggregated scATAC-seq profiles. Together, these features capture distinct and biologically meaningful axes of enhancer-promoter communication, spanning structural compatibility, spatial proximity, and coordinated regulatory activity. Cell aggregation stabilizes accessibility measurements while preserving population-level distinctions. The model is trained using enhancer-promoter pairs supported or excluded by promoter capture Hi-C (PCHiC) [24] and expression quantitative trait loci (eQTLs) evidence, allowing it to learn non-linear combinations of structural constraints and regulatory activity. This results in a generalizable model that captures principles of enhancer-gene regulation, which can be transferred or adapted across datasets and tissues.

#### (iii) Cell-type resolved assignment of enhancer-gene interactions

Following enhancer-gene prediction, cellular specificity is inferred by quantifying the relationship between enhancer and promoter accessibility across populations (Figure 1). Specificity was encoded directly in the scATAC regulatory signal and evaluated through complementary context-aware measures capturing population enrichment, gene-associated enhancer activity, and enhancer-specific target preference, without imposing hard cell-type assignments. This design reflects the biological principle that the same gene may be regulated by different enhancers in different cellular contexts and enables contextual interpretation of predicted interactions within heterogeneous tissues.

Altogether, 3D-SC-EG Profiler is designed to disentangle two complementary aspects of enhancer-gene regulation. On the one hand, it learns general and transferable regulatory principles from chromatin structure and genomic features, capturing constraints that govern enhancer-promoter communication across contexts. On the other hand, it leverages single-cell chromatin accessibility to resolve the cellular environments in which these regulatory relationships are functionally engaged.

We developed the model on chromatin-derived features; evaluated its performance in a benchmarking against state-of-the-art approaches; and here we illustrate how integrating predictions with accessibility patterns yields robust and interpretable cell-type-specific regulatory programs. These analyses are further extended independent cohorts to prove the method machine learning classifier generalizability.

### Model development dataset and construction of chromatin-derived features

To implement and test the 3D-SC-EG Profiler, we used a well-characterized human peripheral blood mononuclear cell (PBMC) single-cell multiome dataset as our model development dataset (9,847 cells, see Methods). This reference dataset provides matched chromatin accessibility and transcriptional profiles at single-cell resolution across major immune cells populations belonging to the lymphoid and myeloid lineages, offering a biologically rich context in which to investigate enhancer-target gene regulation. Within our framework, scATAC-seq profiles represent the primary input for enhancer-gene inference, while matched transcriptomic profiles were used as an orthogonal reference for cell population validation.

Cell populations were defined directly from chromatin accessibility profiles. We annotated cell populations based on promoter accessibility (see Methods), which provides a proxy for transcriptional activity and enables robust annotation directly from scATAC-seq enrichment at established PBMC marker genes (Figure 2a). Using this approach, we recovered the expected immune cells composition, identifying canonical populations (Figure 2b): including B cells (n=762), CD4⁺ T cells (n=3,043), CD8⁺ T cells (n=2,381), NK cells (n=459), and monocytes (n=3,202), which were further divided into clusters grouped by similar chromatin accessibility profiles. These scATAC-based annotations showed excellent correspondence with gene-expression derived labels (supplementary Figure 1a), across both major immune cell types and even at the level of finer subsets (Figure 2c-d). This agreement confirms that promoter-level chromatin accessibility is sufficiently sensitive to capture both broad and subtle aspects of immune cell identity in our model development dataset.

**Figure 2.**
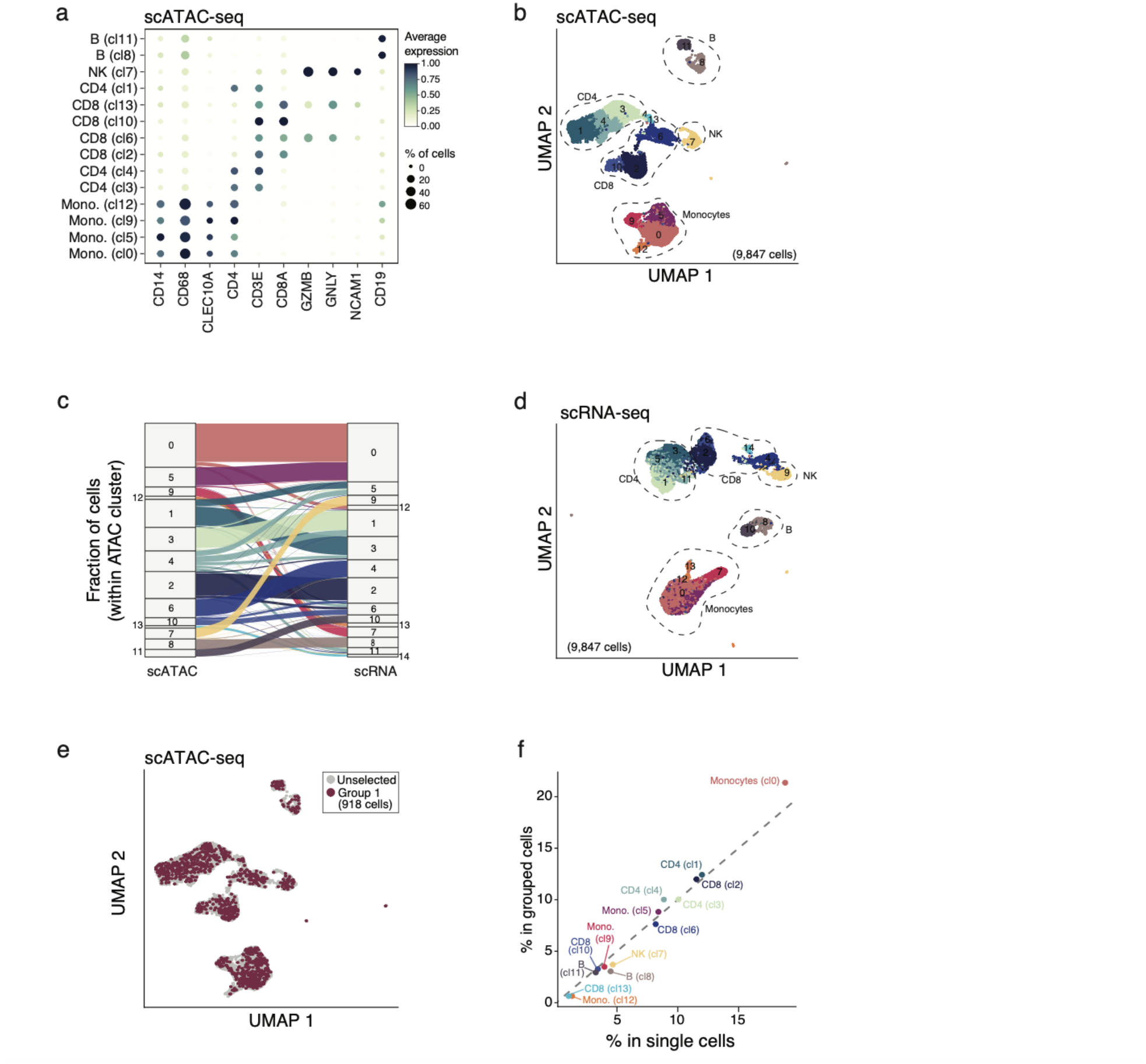
Definition of regulatory regions and scATAC aggregation. **a)** Balloon plot reporting the average activity of selected marker genes (x-axis) in the cells within each of the 14 scATACseq clusters previously identified (y-axis). The size of the point shows the percentage of cells expressing the gene within each cluster, the color gradient indicates the average expression level. **b)** UMAP plot showing clusters of scATAC cells (N=9847). Each point represents an individual cell, colored according to cluster assignment (16 clusters). Clusters were identified using shared nearest neighbor (SNN) modularity optimization. Axes show the reduced dimensions of the UMAP embedding. **c)** Alluvial plot illustrating the relationship between scATAC-seq clusters annotations and annotations based on scRNAseq. The first column represents scATAC clusters obtained by SNN algorithm while the second column displays the scRNAseq clusters. The flow between columns depicts the distribution of cells, emphasizing the correspondence and associations between the scATAC-seq reference annotations and the scRNAseq annotation. **d)** Annotation of scRNA data (n= 9847cells) based on the final refined annotation from scATAC (15 clusters). **e)** UMAP plot of scATAC data used as input for the aggregation procedure. The cells used as centroids for the aggregation algorithm are highlighted in purple (n=918, see color legend). **f)** Comparison between population frequencies estimated from grouped-cell analysis and single-cell analysis across immune cells subclusters. Each point represents an cell type subcluster, with the x-axis indicating the frequency estimated from single-cell profiles and the y-axis representing the corresponding frequency estimated from grouped-cell profiles. The dashed diagonal line corresponds to perfect concordance between the two estimates. Most subclusters are close to the diagonal, thus showing strong agreement between grouped and single-cell frequency estimates, supporting the consistency of the grouping strategy across immune populations.

Regulatory elements (enhancers and promoters) were defined based on the scATAC profiles using peaks called by the CellRanger algorithm on the pooled single cell data (see Methods), ensuring that regulatory regions active in any immune population were included (143,883 peaks). Accessible regions proximal to annotated transcription start sites (TSSs) were considered as promoter-associated (12,403 regions), whereas distal accessible regions outside TSS-proximal windows were considered candidate enhancers (121,145 regions) (supplementary Figure 1b-c-d). To derive stable accessibility estimates in the presence of single-cell sparsity, we applied a k-nearest-neighbor (k-NN) aggregation strategy (see Methods), a common practice in single-cell chromatin analyses. Aggregation was performed within local neighborhoods of cells clustered by similar chromatin accessibility (k=50) (supplementary Figure 1e) and resulted in a final set of 918 aggregated cells (Figure 2e), representative of the starting pool of single cell profiles. Each aggregated profile was assigned to a single cell identity using a majority-rule approach, ensuring that aggregated cells remained biologically coherent without altering the underlying composition of the dataset (Figure 2f). From these aggregated profiles, we computed enhancer-promoter (EP) co-accessibility (see Methods), which captures coordinated regulatory activity for each EP pair within immune populations. Indeed, a key principle often adopted in EP pairing methods is that enhancers and their target gene promoters are expected to be at least partially synchronized in their activity status.

Another central element of 3D-SC-EG Profiler is the integration of multiscale 3D chromatin architecture, consistent with the conceptual rationale introduced in the previous section. Enhancer-promoter communication is constrained by the folding of the genome into Topologically Associating Domains (TADs), which delimit the 3D space within which distal regulatory interactions occur. Because high-resolution Hi-C maps are rarely available at the single-cell level and across all cellular states represented in scATAC-seq datasets, we constructed a multiscale structural compendium using 37 Hi-C datasets (Supplementary Figure 2a-b) spanning diverse biological contexts (Supplementary Table 1). The framework leverages the relative robustness and partial conservation of topological domain organization across cell types, enabling the use of reference chromatin architectures as transferable structural priors for enhancer-promoter 3D proximity and communication. Under this assumption, even when a given cell type is not explicitly represented in the Hi-C compendium, its underlying domain organization is expected to be captured in at least a subset of related datasets. In this way, the compendium provides a proxy for cell-type-specific 3D constraints even for settings where specific Hi-C measurements are not available.

Notably, this compendium includes, among others, also Hi-C data generated from sorted immune populations corresponding to the major PBMC compartments, ensuring close correspondence between the 3D information used by the model and the cellular composition of the single-cell dataset. TADs were identified across multiple resolutions (Figure 3a, Supplementary Figure 2c-d) to capture the hierarchical nature of chromatin folding, determined by their loop extrusion generation mechanism. From these maps, we computed the Hierarchical Contact (HC) score, which quantifies how consistently an enhancer and promoter reside within the same TAD across datasets and scales (Figure 3b) (see Methods). High HC score denotes enhancer-promoter pairs located within stable or recurrent 3D domains, whereas low scores indicate pairs more often separated by TAD boundaries or embedded in less stable TAD structures. By incorporating the HC score, the model leverages structural features that are general and transferable, yet biologically coherent with the populations represented in the single-cell dataset.

**Figure 3.**
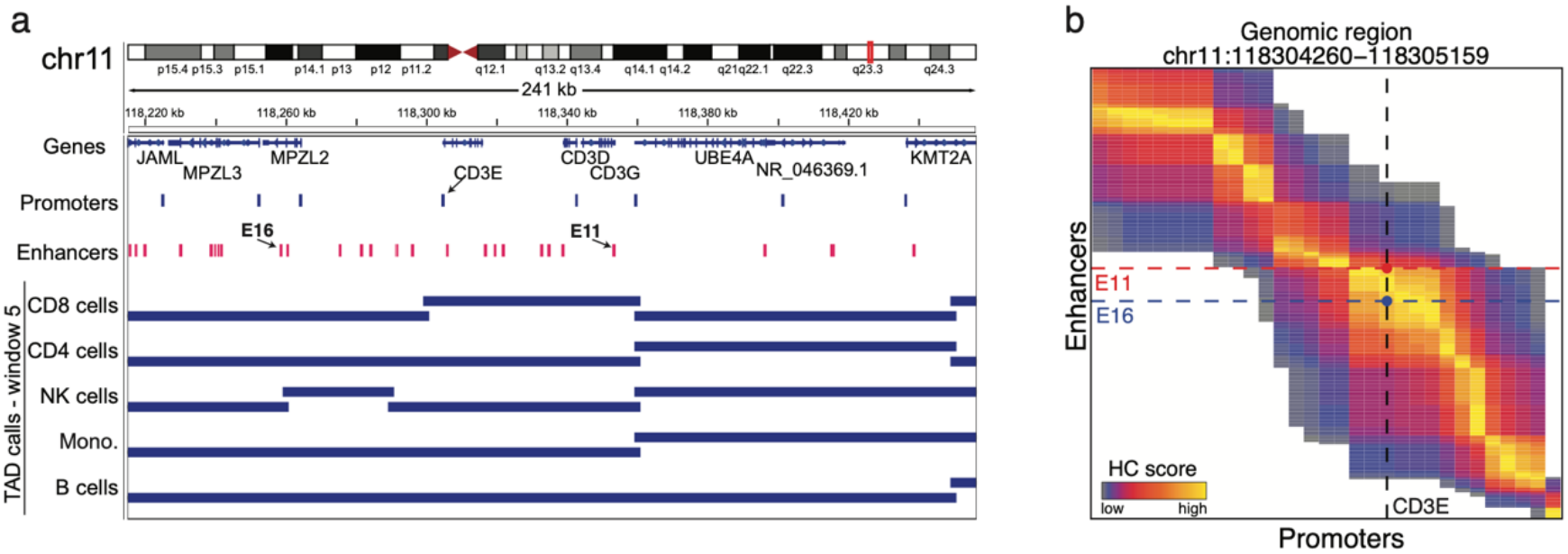
HC score for summarizing the multiscale organization of chromatin 3D architecture. **a)** Genomic tracks visualization of the CD3E gene regulatory region (chr11:118280473-118340260, hg38). The plot shows gene annotation, promoter and enhancer coordinates, and reconstructed topologically associating domains (TADs) generated at DI window 5 from selected immune Hi-C datasets. Two candidate enhancer regions (E11 and E16) associated with the CD3E promoter are highlighted. The reconstructed TAD organization illustrates the chromatin architecture surrounding the CD3E locus across different immune cellular contexts at a specific analysis resolution size. **b)** Heatmap of HC scores across a region around CD3E gene. Rows correspond to enhancer elements and columns to promoter regions, ordered according to genomic coordinates. Color intensity represents the HC interaction score, with warmer colors indicating higher-confidence enhancer-promoter associations. Dashed lines indicate the selected CD3E promoter and the highlighted enhancer regions (E11 and E16), illustrating the local interaction landscape surrounding the target promoter. Despite having similar genomic distance from the CD3E promoter, the enhancer E11 has higher HC score that E16, thus indicating that it is more often co-localized within the same TAD as CD3E promoter.

Candidate enhancer-target gene pairs were then generated by intersecting scATAC-defined regulatory regions with these multiscale structural constraints (HC>37) (Supplementary Figure 2e) and retaining pairs within 1 Mb, a range that included the majority of enhancer-mediated regulatory interactions and reflects the typical span of TAD communication (Supplementary Figure 2c). This resulted in a list of candidate EP pairs (n= 1,025,308) used for the subsequent analyses (Supplementary Figure 2f) including 115,606 enhancers and 12,380 promoters.

Together, these chromatin-derived features, including accessibility-defined regulatory regions, aggregated co-accessibility patterns (EP accessibility correlation), genomic distance, and 3D chromatin constraints (HC score), constitute the foundation on which the supervised classifier learns generalizable enhancer-gene interactions principles.

### Chromatin-informed predictions capture robust enhancer-gene regulatory rules across evidence types

To predict functional enhancer-promoter (EP) interactions, we implemented a supervised machine-learning framework based on eXtreme Gradient Boosting (XGBoost) [27] integrating genomic distance, enhancer-promoter co-accessibility, and multiscale chromatin topology through the HC score (Figure 1, see Methods). Candidate EP pairs were represented as feature vectors capturing complementary aspects of enhancer-promoter communication, and the classifier was trained to distinguish candidate interactions supported by independent experimental regulatory evidence from unsupported candidate pairs according to the reference labeling strategy (see Methods).

Among the 1,025,308 candidate enhancer-promoter pairs identified in the PBMC dataset, 805,279 pairs could be assigned reference labels based on promoter capture Hi-C (pcHi-C) evidence, including 84,536 reference-supported and 720,743 unsupported interactions. pcHi-C datasets (Supplementary Table 2) from immune cell populations were used as the primary source of training labels because they provided a substantially larger set of high-confidence interactions suitable for supervised learning. Whole-blood eQTL data [25] were not used for model training, but instead served as an orthogonal source of regulatory evidence to refine the definition of unsupported interactions and independently evaluate model generalization across evidence types.

As outlined in Figure 4a, to improve robustness and generalization across heterogeneous genomic data, the training strategy incorporated balances resampling (1:1ratio between supported and unsupported interactions), 10-fold cross-validation for hyperparameter optimization (Supplementary Figure 3a), and ensemble learning through repeated subsampling of the training data (100 classifiers) (see Methods). Model performance was evaluated using an independent set (hereinafter called validation set) of 80,528 enhancer-promoter interactions withheld prior to training (8,454 supported and 72,074 unsupported), ensuring that all reported metrics reflect predictions on unseen data.

**Figure 4.**
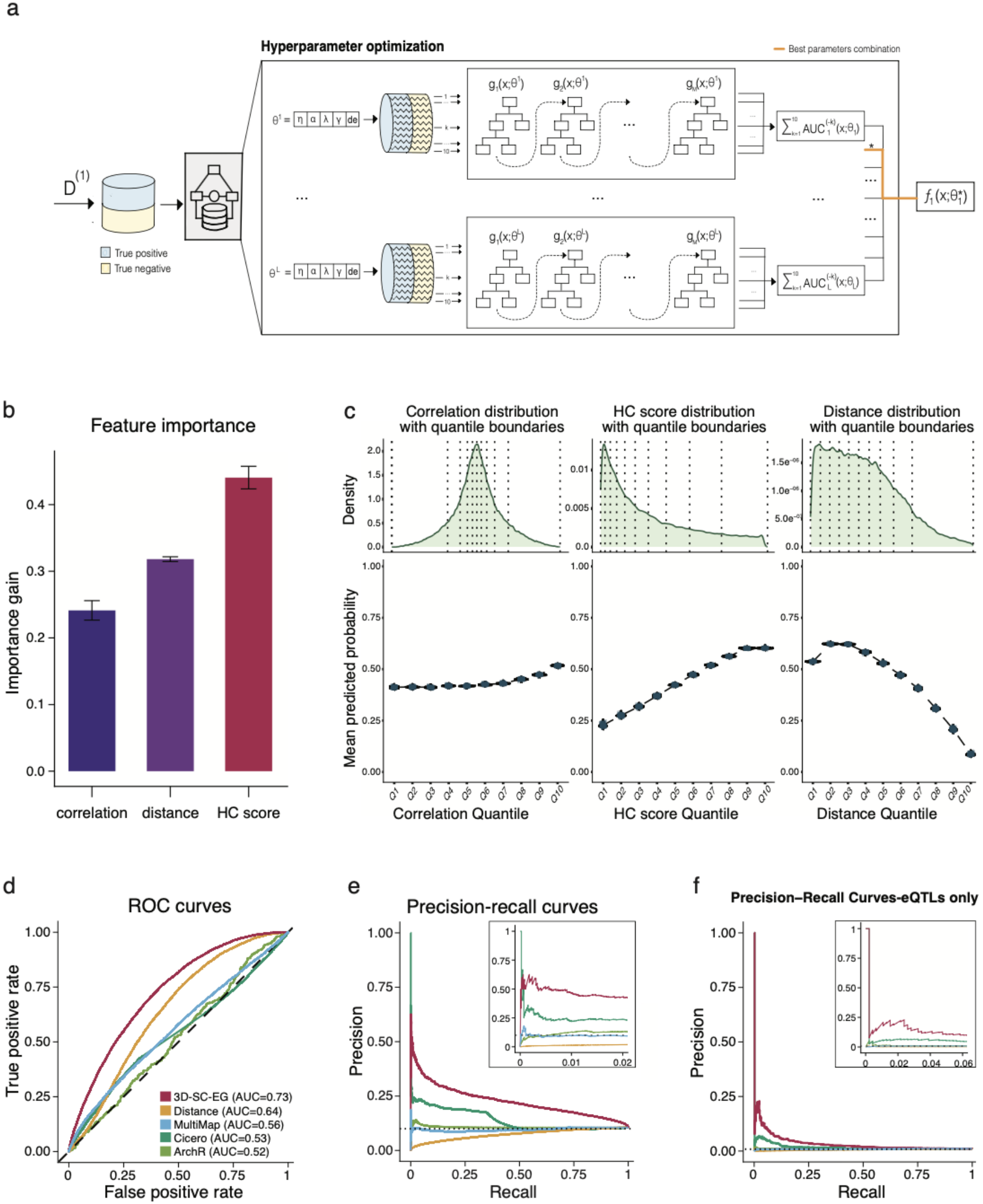
Performance assessment and benchmarking vs other methods. **a)** Schematic overview of the machine learning pipeline. True positive enhancer-promoter interactions derived from pcHi-C datasets were combined with true negative examples to generate the training dataset. Data were split into training (70%) and test (30%) sets. Hyperparameter optimization was performed using 10-fold cross-validation within an XGBoost framework. For each hyperparameter configuration, models were trained across cross-validation folds and evaluated using AUC. The final prediction model was generated as an ensemble of the 100 top-performing models selected across the optimization procedure. **b)** Feature importance gain rankings for the XGBoost model, calculated based on median gain across the 100 trained models. Each feature is accompanied by error bars representing standard deviations, indicating variability across models. **c)** Trend of median predicted probabilities across feature quantiles. Top panels show the distributions of correlation, HC score, and genomic distance, respectively, with dashed vertical lines indicating quantile boundaries. Bottom panels display the distribution of median predicted probabilities across the 100 trained models for each quantile using violin plots, with embedded boxplots indicating median and interquartile range. The overlaid interpolation line marks the trend observed in the best-performing model, highlighting the relationship between feature quantiles and the probability of enhancer-promoter interaction. In particular, increasing HC score quantiles were associated with progressively higher predicted interaction probabilities, whereas genomic distance showed an inverse relationship and correlation displayed a weaker trend. **d)** Receiver operating characteristic (ROC) curves comparing the predictive performance of the proposed model against existing approaches, including ArchR, Cicero, Multimap and distance-based scoring. The 3D-SC-EG model achieved the highest classification performance (AUC = 0.73). **e)** Precision-recall (PR) curves comparing methods across the full test dataset. Inset shows zoomed views of the low-recall region. The 3D-SC-EG model consistently achieved improved precision across recall levels. **f)** Precision-recall curves restricted to enhancer-promoter pairs supported exclusively by eQTL interactions. Inset shows magnified low-recall regions. The 3D-SC-EG model maintained superior precision compared with alternative methods in this challenging subset.

Model training generated an ensemble of 100 optimized classifier showing consistently robust performance across cross-validation folds (mean accuracy=0.65 and mean AUC=0.70 using a default prediction probability threshold of 0.5). Comparable performance was retained on the independent validation set (accuracy = 0.60; AUC = 0.73, probability threshold of 0.5), despite we didn’t force the balance between supported and unsupported interactions applied during training. These results indicate that balanced resampling (1:1 ratio) enables robust estimation of enhancer-gene regulatory principles that generalize effectively to the original highly imbalanced distribution of candidate regulatory interactions observed in the PBMC dataset (1:10 ratio). Increasing the model probability threshold progressively improved classification accuracy (Supplementary Figure 3b), exceeding 70% already at a threshold of 0.6, consistent with the confidence-ranking behavior of the classifier.

Feature contribution analysis revealed distinct contributions of the three chromatin-derived features to enhancer-promoter prediction (Figure 4b). The HC score represented the most influential feature (0.44, sd=0.02), highlighting the central role of 3D chromatin topology in constraining for enhancer-promoter communication, compared to linear genomic distance (0.32, sd=0.003) and enhancer-promoter co-accessibility (0.24, sd=0.01). Consistent with these feature contributions, predicted interaction probabilities increased progressively with higher HC scores and stronger enhancer-promoter co-accessibility, whereas they decreased with increasing genomic distance (Figure 4c). Together, these results indicate that chromatin topology and spatial proximity define the principal structural constraints underlying enhancer-gene communication, while co-accessibility provides additional population-specific regulatory information.

We next benchmarked 3D-SC-EG Profiler against existing state-of-the-art enhancer-gene inference methods, including Cicero, ArchR, and scMultiMAP [13, 14, 37], using the independent validation set of pcHi-C-supported interactions. Across receiver operating characteristic (ROC) analyses (Figure 4d), 3D-SC-EG Profiler consistently outperformed all alternative approaches, showing improved discrimination between supported and unsupported enhancer-promoter interactions across the full prediction range. As the reference benchmark interactions set is imbalanced toward unsupported interactions, we additionally evaluated model performance using precision-recall (PR) analyses (Figure 4e), which more accurately reflect the enrichment of supported regulatory interactions among top-ranked predictions. Under this framework, 3D-SC-EG Profiler retained superior performance, showing stronger enrichment of reference-supported enhancer-promoter interactions within the highest-confidence predictions compared with co-variation-based approaches.

Although pcHi-C-supported interactions used for benchmarking were excluded from model optimization, they remain partially linked to the structural principles underlying the training framework. We therefore sought a more orthogonal evaluation by re-annotating a subset of candidate enhancer-promoter interactions using whole-blood eQTL associations as an alternative source of regulatory support. This resulted in 43,175 candidate pairs (462 supported and 42,713 unsupported pairs; 1:100 ratio), which were not used for model training (independent validation set) and showed only minimal overlap with the pcHi-C-supported interaction set (96 shared interactions). Importantly, pcHi-C and eQTL datasets capture conceptually distinct aspects of enhancer-gene regulation, reflecting physical chromatin interactions and expression-associated regulatory effects, respectively, and differ substantially in both genomic distance distribution and class imbalance structure (Supplementary Figure 3c). Despite these differences and the substantially higher imbalance of the eQTL benchmark, 3D-SC-EG Profiler maintained strong predictive performance across the full eQTL dataset (Figure 4f). These results indicate that the framework captures enhancer-gene regulatory principles that generalize across distinct and heterogeneous sources of regulatory evidence.

Consistent with the feature contribution analysis, the superior performance of 3D-SC-EG Profiler likely derives from the integration of structural chromatin constraints with coordinated accessibility patterns. Whereas co-variation-based methods primarily rely on local co-accessibility (Cicero) or joint accessibility-expression (ArchR, scMultiMAP) relationships, in our method the HC score introduces an additional layer of multiscale topological compatibility that remains informative across broader genomic distances and heterogeneous cellular contexts.

### Cell-type-resolved enhancer-target gene interactions reveal robust and interpretable population-specific regulatory programs

After defining the regulatory rules captured by the classifier, we next examined the cellular contexts in which enhancer-promoter interactions operate (Figure 1b). While the supervised model predicts whether an interaction is compatible with the learned regulatory principles independently of cell identity, its specificity emerges from the accessibility patterns of the cells in which the enhancer and promoter are jointly active. Integrating the predictions with single-cell accessibility profiles we can reconstruct cell-state-specific regulatory programs, so as to identify cell sub-population specific enhancer-gene regulatory interactions, with relevant implications for understanding biological processes.

Because this analysis does not involve additional model fitting, enhancer-promoter probabilities were estimated across the full candidate interaction space (1,025,308 pairs), ensuring that interactions are evaluated within the complete cellular landscape rather than within subsampled partitions used for classifier optimization. Using an intentionally permissive XGBoost prediction threshold (0.5) to retain enhancer-promoter interactions broadly compatible with the learned regulatory principles for subsequent context-aware refinement, the framework identified 465,823 predicted enhancer-promoter pairs.

To resolve regulatory specificity, we quantified how enhancer and promoter accessibility patterns relate to cellular context, gene accessibility, and enhancer targeting behavior across populations using three complementary regulatory enrichment statistics (Figure 5a). These measures capture whether i) enhancer-promoter co-activity is preferentially enriched within a specific cell sub-population (*OE_p_*), ii) enhancer accessibility is selectively associated with activation of the linked gene within a population (*OE_e_*), and iii) an enhancer preferentially associates with a specific target promoter relative to its alternative candidates (*OE*_*g*_) (see Methods). Because each promoter region was linked to only one annotated gene, predicted enhancer-promoter interactions are hereafter discussed as enhancer-gene relationships to facilitate interpretation of population-specific regulatory programs. Together, these conditional-probability-like estimates describe how enhancer-mediated regulatory activity is distributed across cellular populations and target genes (Figure 5b).

**Figure 5.**
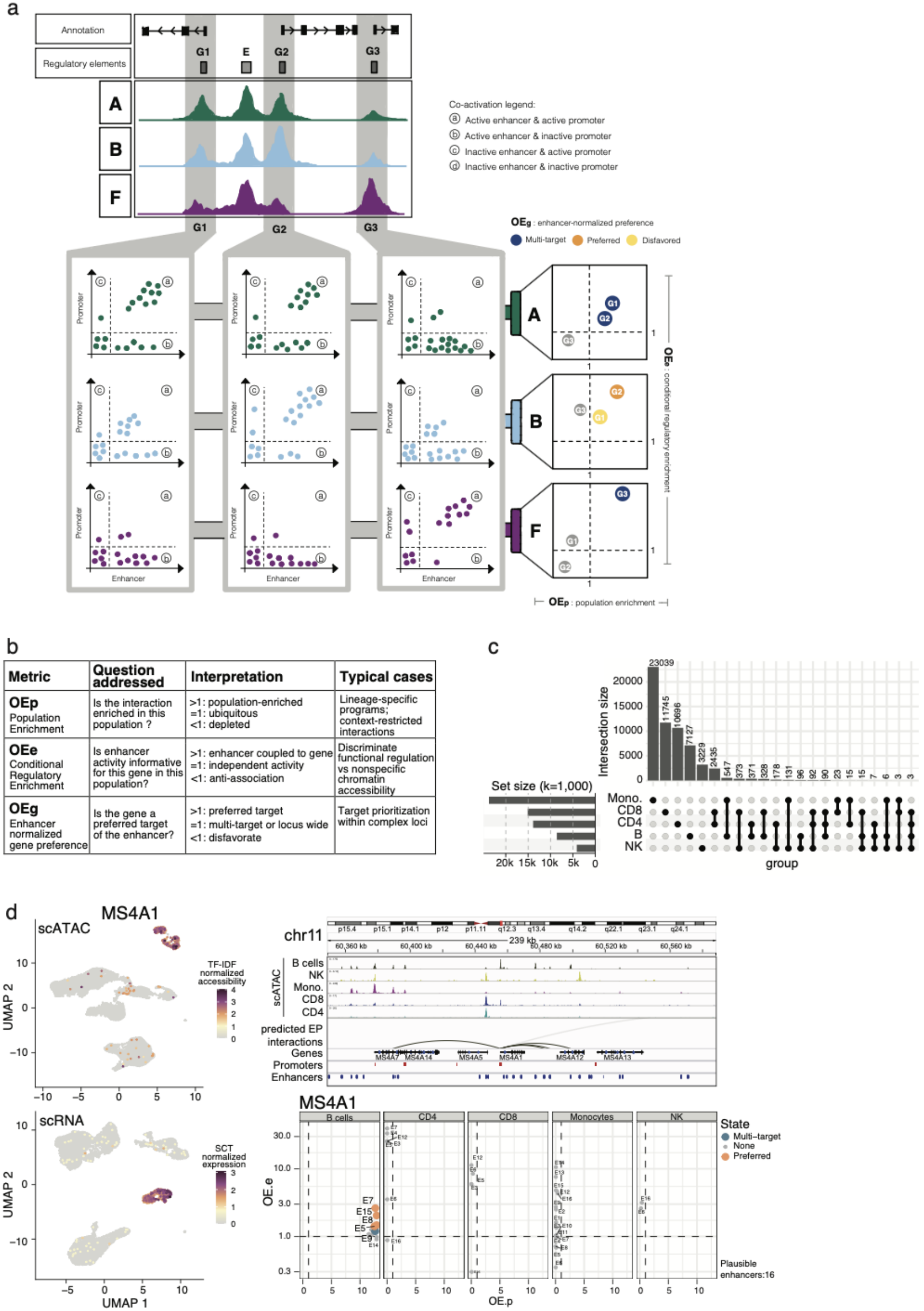
Definition of main population specific EP pairs. **a)** Schematic overview of the annotation framework used to characterize predicted enhancer-promoter (EP) interactions across immune cell populations. The model integrates population-specific accessibility profiles and OE-derived metrics to classify enhancer activity and prioritize biologically relevant EP interactions. **b)** Summary of the three observed over expected (OE) metrics used for EP cell type specificity annotation. OE.p (population enrichment) quantifies whether an interaction is enriched within a specific cellular population; OE.e (conditional regulatory enrichment) evaluates whether enhancer accessibility is preferentially associated with promoter activation in each context; OE.g (enhancer-normalized target gene preference) measures the relative preference of an enhancer toward specific target genes. Typical biological interpretations and representative use cases for each metric are reported. **c)** UpSetR plot summarizing the overlap of plausible enhancer-promoter interactions across immune cell populations. Vertical bars indicate the number of interactions detected within individual populations or shared across combinations of populations (as marked in the dot and line diagram below). Horizontal bars represent the total number of interactions identified per population. **d)** Example of population-specific EP interaction annotation at the MS4A1 (CD20) locus. Left panels show UMAPS for accessibility and expression of MS4A1 across single cell genomic data. The genome browser view displays chromatin accessibility tracks and candidate regulatory regions surrounding the MS4A1 locus. Scatter plots display OE.e versus OE.p values for candidate enhancers associated with the MS4A1 promoter across B cells, CD4 T cells, CD8 T cells, monocytes, and NK cells. Dashed lines indicate decision thresholds used for enhancer prioritization. Highlighted enhancers identify B-cell-specific regulatory elements preferentially associated with MS4A1 activation.

Across the 60,549 interactions, involving 10,158 genes and 36,382 enhancers, assigned with population-specific regulatory annotations (enrichment p-value≤0.05 used to quantify enrichment confidence rather than to impose binary regulatory assignments, see Methods), regulatory specificity was predominantly confined within individual immune populations (Figure 5c). Overall, 92.2% of annotated interactions were assigned to a single major population, indicating that enhancer-mediated regulatory programs are largely population-restricted within the PBMC chromatin landscape. Shared regulatory interactions across multiple populations were comparatively rare (generally <1%) and primarily involved biologically related lineages. Notably, the most prominent overlap (5%) was observed between CD4 and CD8 T-cell sub-populations, consistent with their shared developmental and transcriptional programs, whereas broader cross-lineage sharing remained limited.

This organization was readily observed across canonical immune lineage markers. Enhancer-gene interactions associated with well-characterized immune cells identity genes showed highly coherent regulatory assignments restricted to their corresponding cellular populations. For example, enhancer-gene interactions linked to the B-cell marker MS4A1 (CD20) (Figure 5d) were almost exclusively enriched within B cells, whereas enhancer-gene interactions linked to the pan-T-cell marker CD3E were enriched across both T-cell populations (Supplementary Figure 4a). Instead, CD8A-associated interactions localized specifically to the CD8 T-cell compartment (Supplementary Figure 4b). Similarly, enhancer-gene interactions associated with the monocyte marker CD68 were selectively recovered within the monocyte population (Supplementary Figure 4c). Across these loci, the framework identified both preferential enhancer-gene relationships and broader multi-target enhancer activity, indicating that regulatory specificity emerges not only from population restriction but also from differential enhancer targeting behavior within the same locus.

Consistent with the global overlap between distinct cell types occurred within CD4 and CD8 T-cell compartments (Figure 5c), several enhancers for CD3E (5 out of 19 predicted) were enriched across both T-cell populations and displayed coordinated activity across both of them (Supplementary Figure 4a). Instead other enhancers (5 and 9 out 19, respectively) showed preferential coupling within only one lineage, suggesting that shared transcriptional programs can be supported by both common and lineage-biased enhancer usage. A similar but more pronounced pattern emerged for cytotoxic genes such as GNLY and GZMB. Although enhancer-gene interactions were enriched in both CD8 and NK populations (Supplementary Figure 5a-b), only a smaller subset of enhancers showed shared regulatory activity across the two cytotoxic lineages (0 out of 10 for GNLY, and 2 out of 15 GZMB, respectively), whereas most interactions remained population-specific (9 out of 10 for GNLY and 13 out of 15 for GZMB).

To investigate whether these apparently shared regulatory programs could be further resolved with a more refined classification of cell sub-populations, we repeated the analysis using subclusters defined within the major immune cell populations. Increasing cellular granularity expanded the number of population-assigned interactions to 82,807 (10,684 genes and 44,531 enhancers), likely reflecting reduced intra-population variability and improved resolution of context-specific regulatory coupling. Despite this increased granularity, EG interactions remained highly confined within individual subpopulations (84.7%), with limited sharing primarily still restricted with subclusters of the same lineage or to biologically related T-cell compartments (1.91%) (Supplementary Figure 6a). Consistent with this increased resolution, the fraction of *Multi-target* enhancer–gene interactions (Figure 5b), in which an enhancer displays comparable regulatory coupling with multiple candidate target genes within the same population, decreased substantially across most major populations, accompanied by a corresponding increase in Preferred and Unique regulatory relationships (Figure 6a). This effect was particularly evident within the monocyte compartment, where *Multi-target* interactions represented 53.4% of annotated enhancer-gene relationships at the major-population level but dropped markedly across individual monocytes subclusters ( 4.1, 11, 20.1 and 43.7%, respectively, Figure 6a) These observations suggest that a considerable fraction of apparently shared enhancer activity arises from the coexistence of multiple regulatory states within broad immune populations. Refining cellular annotations therefore reveals enhancer programs that are increasingly restricted to specific functional subpopulations. These results indicate that 3D-SC-EG Profiler robustly resolves regulatory specificity across hierarchical levels of immune organization, progressively revealing finer subpopulation-specific enhancer programs as cellular resolution increases.

**Figure 6.**
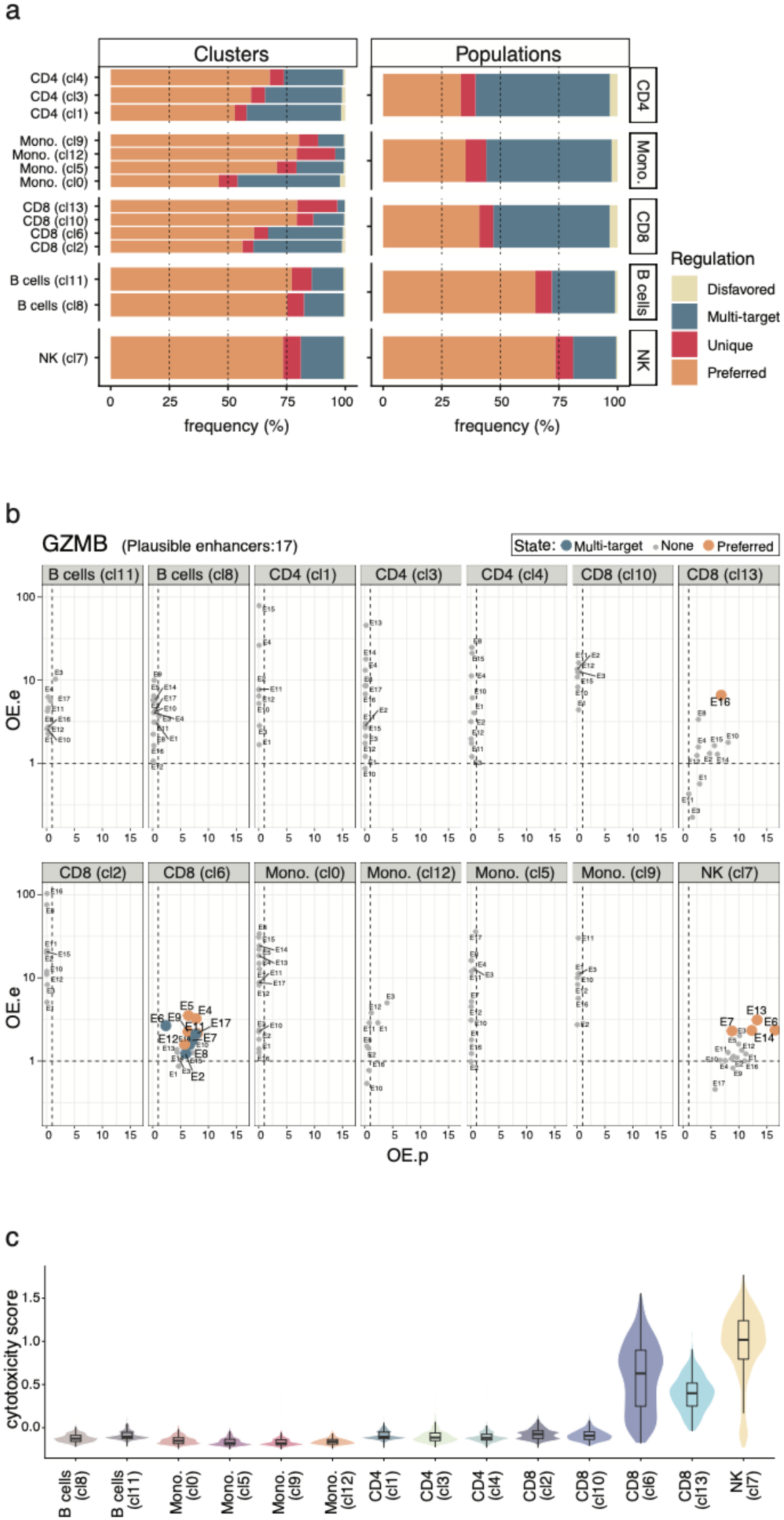
Definition of sub-population specific EP pairs. **a)** Composition of EP regulatory interactions specificity across PBMC cell type clusters and main populations. Stacked bar plots show the proportion of predicted enhancer-gene interactions classified as Preferred, Multi-target, Unique, or Disfavored within individual clusters (left) and their corresponding aggregated populations (right). Regulatory-state compositions were highly consistent between clusters and populations, indicating that the inferred enhancer-gene regulatory architecture is robust to the level of cellular aggregation while preserving lineage-specific regulatory patterns. **b)** Regulatory enhancer prioritization at the GZMB locus across immune populations and subclusters. Scatter plots show OE.e versus OE.p distributions for candidate enhancers associated with GZMB. Population-specific enrichments are identified in NK-cell-specific regulatory enhancers together with enhancer programs selectively active in cytotoxic CD8 T-cell subclusters. Highlighted enhancer candidates define distinct regulatory modules associated with cytotoxic immune states. **c)** Violin plot showing the distribution of cytotoxicity scores across immune cell clusters. Clusters corresponding to CD8 and NK populations exhibit the highest cytotoxicity signatures, consistent with the regulatory enhancer programs identified in the EP interaction analysis.

This progressive refinement of regulatory specificity was clearly illustrated by the CD3E locus (Supplementary Figure 6b). Although several CD3E-associated enhancers appeared shared across CD4 and CD8 populations at the major-population level, finer-grained analysis revealed preferential enhancer usage across distinct T-cell subpopulations, including CD4 cluster 3 and 4, and CD8 clusters 2, 6 and 13. Thus, enhancer configurations that initially appeared broadly shared progressively resolved into more specific subpopulation-associated regulatory programs while preserving the broader T-cell-restricted regulatory structure. Similarly, finer-grained analysis of GZMB locus revealed that regulatory specificity largely restricted to cytotoxic cellular states (Figure 6b), including NK cluster 7 and CD8 clusters 6 and 13, consistent with transcriptional cytotoxic signatures (Figure 6c). Together, these results indicate that 3D-SC-EG Profiler resolves regulatory programs across hierarchical levels of immune organization, capturing not only major lineage-specific regulatory landscapes but also finer functional states embedded within broader cellular populations.

Together, these analyses demonstrate that by integrating structural regulatory compatibility with single-cell accessibility patterns, 3D-SC-EG Profiler resolves enhancer-gene regulatory programs across hierarchical levels of immune organization, capturing both shared and population-restricted enhancer usage without relying on hard assignment thresholds or predefined cellular partitions.

### Application to matched PBMC and BMMC samples reveals lineage-restricted and progenitor-associated regulatory architectures

To further evaluate the generalizability of 3D-SC-EG Profiler beyond the PBMC cohort used for model development, we applied the framework to an independent hematopoietic dataset comprising matched peripheral blood (PBMCs) and bone marrow (BMMCs) mononuclear cells obtained from healthy donors (Figure 7a,c) [19]. Compared with the original dataset, this cohort contained substantially more cells (33,819 versus 9,847), originated from independent individuals, and exhibited greater biological and technical heterogeneity. Moreover, the experimental design included CD34-enriched fractions, intentionally extending the analysis toward early hematopoietic compartments that were not represented in the original PBMC cohort. Consequently, the dataset encompassed a broad spectrum of developmental states, including hematopoietic stem cells (HSCs), common lymphoid progenitors (CLPs), common myeloid progenitor/Lympoid-primed multipotent progenitor (CMP/LMPP) populations, granulocyte-monocyte progenitors (GMPs), neutrophil progenitors, erythroid cells, and mature immune populations (Figures 7a,c). Together, these features provided a stringent independent validation setting to assess whether enhancer-gene regulatory programs inferred by 3D-SC-EG Profiler remain consistent across cellular environments characterized by distinct cellular composition, development hierarchies, and source of biological and technical variability.

**Figure 7.**
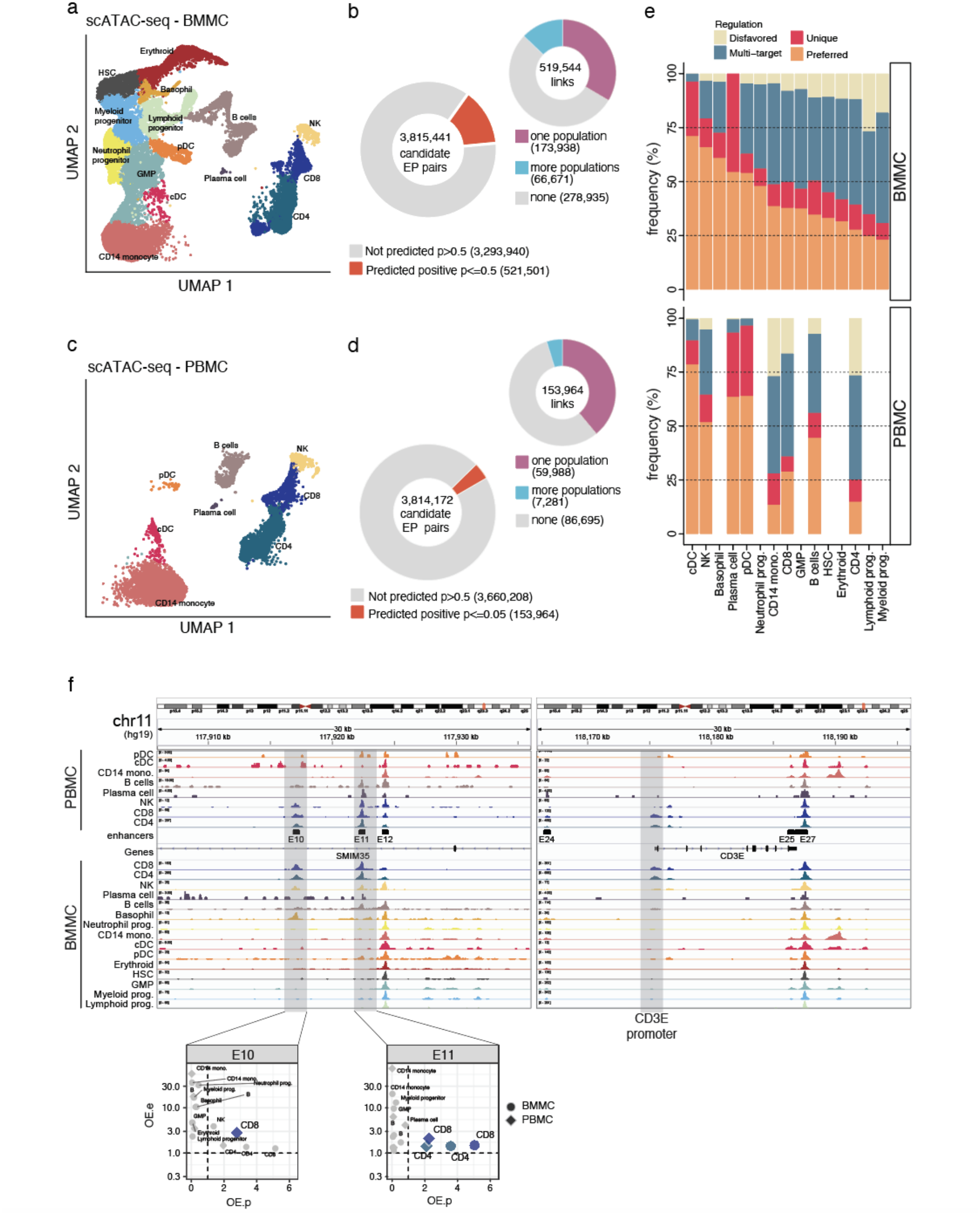
3DSC-EG profiler method on independent dataset. **a)** UMAP representation of the scATAC-seq BMMC dataset used as an independent test cohort. Cells are colored according to annotated cell populations, including CD4 T cells, CD8 T cells, NK cells, monocytes, progenitor populations, and erythroid-related compartments. **b)** Donut plot summarizing enhancer-promoter interaction prediction results for the BMMC dataset. Out of 3,815,441 candidate enhancer-promoter pairs evaluated by the model, a subset (n=521,501) was classified as high-confidence positive interactions, while the remaining pairs were not predicted as interacting. The right donut chart shows the distribution of predicted interactions according to the number of cell populations in which they were identified. Most predicted interactions were population-specific (173,938 links), while a smaller fraction was shared across multiple populations (66,671 links). A substantial proportion of candidate pairs were not predicted in any population (278,935 links), highlighting the cell-type specificity of enhancer-gene regulatory programs in the bone marrow compartment. **c)** UMAP representation of the scATAC-seq PBMC dataset used as a second independent test cohort. Cells are annotated according to cell populations, including CD4 T cells, CD8 T cells, NK cells, monocytes, dendritic cells, and progenitor compartments. **d)** Donut chart summarizing the classification of 3,814,172 candidate enhancer-promoter pairs evaluated by 3D-SC-EG Profiler. A total of 153,964 pairs were predicted as positive interactions (predicted probability <= 0.5), whereas 3,660,208 candidate pairs were not predicted as interacting. The right donut chart shows the distribution of predicted interactions across cell populations. Most interactions were restricted to a single population (59,988 links), while only 7,281 interactions were shared across multiple populations, highlighting the high degree of cell-type specificity of enhancer-gene regulatory programs in peripheral blood. **e)** Composition of EP regulatory interaction specificity among predicted enhancer-gene interactions across BMMC and populations. Preferred interactions constitute the dominant regulatory category in most populations, while the relative contribution of Multi-target, Unique, and Disfavored interactions varies across cell types, reflecting distinct lineage-specific regulatory programs. **f)** Representative enhancer-gene interactions at the CD3E locus in the BMMC and PBMC validation datasets. Genomic tracks show chromatin accessibility profiles across cell populations together with selected enhancer-promoter interactions. Dot plots summarize enhancer enrichment (OE.e) and gene enrichment (OE.p) across populations. Enhancers E10 and E11 display preferential activity in CD4 and CD8 T cells, consistent with the lineage-specific expression pattern of CD3E. Circles indicate BMMC populations and diamonds indicate PBMC populations.

Despite the large number of candidate enhancer-promoter pairs, only a limited subset was predicted as regulatory interactions in both datasets (Figure 7b,d). Notably, predicted interactions were predominantly population-specific, while multi-population interactions were enriched in BMMCs (12.8%) relative to PBMCs (4.7%), consistent with the presence of closely related hematopoietic progenitors and differentiated cell states within the bone marrow environment.

Analysis of the regulatory states assigned to predicted enhancer-gene interactions revealed substantial differences across cell populations and between datasets (Figure 7e). While preferred interactions represented the dominant regulatory mode in most populations, the relative contribution of multi-target, unique and disfavored interactions varied according to cellular identity. Notably, BMMC populations generally exhibited a higher proportion of preferred interactions, whereas PBMC populations showed a larger contribution of multi-target and disfavored interactions. Together, these results indicate that 3D-SC-EG Profiler captures distinct regulatory architectures across cellular contexts, reflecting differences in lineage identity and developmental state.

We first revisited the CD3E locus, which previously served as a representative example of a T-cell regulatory program in the PBMC analysis. Consistent with the original observations, predicted enhancer-gene interactions in PBMCs were almost exclusively restricted to CD4 and CD8 T-cell populations (Figure 7f and Supplementary Figure 7a). Most interactions were supported by *Multi-target* enhancers shared between the two T-cell compartments, indicating the presence of a common regulatory backbone underlying T-cell identity, whereas a smaller subset of *Preferred* enhancers displayed stronger enrichment within individual T-cell populations. Remarkably, a highly similar regulatory architecture was recovered in BMMCs despite the substantially increased cellular diversity of the dataset. Predicted interactions remained concentrated within CD4 and CD8 populations, with only limited representation in CLPs and other closely related lymphoid developmental compartments (Supplementary Figure 7a).

Having confirmed the preservation of a canonical T-cell regulatory program across datasets, we next examined whether the framework could recover regulatory architectures associated with cellular states that were largely absent from the training cohort. The CD34 locus provided a particularly informative example. In PBMCs, the framework identified only a single candidate enhancer and no significant enhancer-gene interactions (Supplementary Figure 7b). In contrast, the BMMC dataset revealed an extensive regulatory landscape comprising approximately eighty candidate enhancers and multiple significant enhancer-gene associations (Supplementary Figure 7b). Predicted interactions were distributed across HSCs, CLPs, CMP/LMPP populations, GMPs, neutrophil progenitors and erythroid cells, consistent with the established role of CD34 in early hematopoietic differentiation. Notably, several interactions were supported by *Unique* and *Preferred* enhancers, indicating that stem- and progenitor-associated regulatory programs are mediated by regulatory elements that are largely absent from mature peripheral immune populations. Thus, unlike the CD3E locus, where regulatory specificity primarily emerged through differential enhancer usage within a shared regulatory landscape, the CD34 locus displayed a substantially expanded repertoire of candidate regulatory elements that became accessible only in progenitor-enriched cellular contexts.

We next asked whether similar principles could be observed within regulatory programs operating across multiple stages of lineage commitment. As a final example, we investigated CEBPA, a master regulator of myeloid commitment and granulocytic differentiation. In PBMC samples, predicted CEBPA-associated enhancers were primarily enriched in CD14 monocytes, consistent with the predominance of mature myeloid cells in peripheral blood (Supplementary Figure 8a). A smaller subset of enhancers was also detected in NK and CD8 T cells, in agreement with previous reports describing low but measurable CEBPA activity outside the canonical myeloid compartment [ref]. In the bone marrow dataset, the regulatory landscape expanded substantially, with enhancer activity extending across CMP/LMPPs, GMPs, neutrophil progenitors, basophils, and additional immature myeloid populations (Supplementary Figure 8a). This broader distribution closely reflects the established role of CEBPA throughout early myelopoiesis and granulocyte development.

Importantly, the analysis revealed both conserved and population-specific enhancer usage. Several enhancer-gene associations were shared between PBMC and bone marrow samples, suggesting the presence of a core CEBPA regulatory module maintained across differentiation states. In contrast, additional enhancers became preferentially associated with specific progenitor populations, particularly GMPs and neutrophil progenitors, indicating progressive regulatory specialization along the myeloid lineage.

Collectively, these analyses support the ability of 3D-SC-EG Profiler to generalize across independent datasets characterized by distinct cellular compositions, developmental hierarchies, and sources of biological and technical variability. Across all three loci examined, the framework consistently recovered regulatory programs that were concordant with established biology knowledge, while simultaneously capturing context-dependent enhancer usage associated with specific differentiation states. These observations suggest that the regulatory principles learned by the model remain informative across diverse contexts, enabling the recovery of both conserved lineage-defining regulatory modules and context-specific enhancer activity in cellular environments that differ substantially from those used for training.

## DISCUSSION

Here we present 3D-SC-EG Profiler, a computational framework to inferring enhancer-target gene interactions from single-cell epigenomic profiles, integrating principles of 3D genome organization with context-aware regulatory activity. The framework is designed to answer a crucial biological question: what are the enhancer-target gene regulatory interactions specifically defining cell sub-populations identity? This is achieved by addressing a central challenge in single-cell regulatory genomics: how to derive robust and interpretable regulatory interactions from sparse and heterogeneous chromatin accessibility profiles while preserving cellular context.

To this end, 3D-SC-EG profiler separates the inference of generalizable enhancer-gene regulatory rules from the resolution of context-specific activity, allowing structural and genomic constraints to be learned independently of cell identity and subsequently projected into the cellular landscape.

By combining multiscale 3D chromatin architecture with accessibility-based measures of regulatory coordination, the framework provides an integrative strategy for linking distal regulatory elements to their target genes without requiring matched Hi-C or transcriptomic data at single-cell resolution. This design enables enhancer-gene interactions to be identified based on shared regulatory logic while retaining the flexibility to interpret how these interactions operate across heterogeneous cellular populations. As such, 3D-SC-EG Profiler establishes a conceptual and methodological bridge between genome structure and single-cell regulatory activity, offering a general strategy for reconstructing regulatory architectures in complex tissues.

Key advantages and points of strength of 3D-SC-EG Profiler with respect to other methods include the explicit integration of multiscale 3D chromatin architecture into enhancer-gene inference. By leveraging the Hierarchical Contact (HC) score the framework incorporates structural constraints that govern enhancer-promoter communication without requiring cell-type-matched Hi-C data. This strategy exploits the relative robustness and partial conservation of domain-level genome organization, allowing structural compatibility to be modeled in a transferable manner. Importantly, the contribution of 3D architecture emerges as complementary to linear genomic distance and chromatin accessibility, highlighting the multi-dimensional nature of enhancer-gene regulation and reinforcing the need to integrate orthogonal sources of information.

A second defining feature of the framework is its two-level logic for regulatory inference. The supervised component is designed to learn general enhancer-gene regulatory rules that are shared across cellular contexts, whereas cell-type specificity is resolved *post hoc* through context-aware analysis of regulatory elements activity. By separating the learning of regulatory constraints from their contextual interpretation, the framework limits the influence of cell identity on interaction inference, supporting transferability beyond the dataset used for model development. This design enables the recovery of both strong lineage-restricted interactions and more subtle regulatory programs associated with overlapping or rare cellular states, without relying on fine-grained clustering or explicit subpopulation definitions.

From a methodological standpoint, 3D-SC-EG Profiler avoids reliance on rigid cut-off thresholds. Initial prediction is permissive, while subsequent context-aware measures refine specificity based on the strength and robustness of the regulatory signal. Statistical significance estimates are used to quantify confidence rather than to impose binary inclusion criteria, allowing weak or sparsely supported interactions to be deprioritized. This progressive refinement reduces sensitivity to parameter choices and contributes to the robustness of the inferred regulatory interactions across datasets with varying degrees of sparsity and cellular complexity.

The framework also offers practical advantages in terms of computational efficiency and reusability. While the supervised training phase requires substantial computational resources, this cost is required only once to learn generalizable regulatory constraints. Once trained, the model can be applied directly to new scATAC-seq datasets without retraining, enabling faster inference of enhancer-gene interactions. The subsequent context-aware specificity assignment is likewise computationally efficient, facilitating scalable application across large studies and supporting reuse of the framework in diverse experimental settings. As such, we are sharing along with this manuscript a public repository with the code for 3D-SC-EG Profiler, including our pre-trained model that can be readily applied to other datasets.

Finally, although the primary model development was conducted on a well-characterized PBMC dataset, application to an independent dataset combining PBMC and BMMC provides evidence that the framework is not tailored to a single experimental system. This analysis supports the transferability of the learned regulatory rules. Together, these strengths underscore the flexibility of the framework and its suitability for studying regulatory architectures in heterogeneous cellular systems.

While 3D-SC-EG Profiler provides a flexible and robust framework for enhancer-gene inference, its scope of applicability and current limitations should be considered. A primary boundary of the present study concerns the reference data used to train the supervised component. The model relies on curated enhancer-promoter interactions supported by promoter capture Hi-C and eQTL evidence, which are known to be covering specific genomic distances, tissues, and regulatory mechanisms. Although the use of independent evidence sources and careful data partitioning mitigates overfitting, these biases may influence the types of regulatory interactions most readily captured by the model.

A second limitation arises from the use of bulk Hi-C data to estimate 3D chromatin constraints. While domain-level features such as TAD boundaries are generally robust and conserved, bulk Hi-C cannot capture fine-scale or condition-specific chromatin reorganization that may occur in particular cellular states. Therefore, regulatory interactions mediated by highly dynamic or transient looping events may not be fully represented within the current framework.

However, these limitation reflect broader constraints of the field, as high-resolution, context-matched 3D genome data remain unavailable for most single-cell settings and systematic functional validation of true positive and true negative enhancer promoter interactions are limited.

The modular design of 3D-SC-EG Profiler naturally enables several extensions that could further enhance its applicability and biological resolution. Because the supervised component learns a shared set of general enhancer-gene regulatory rules, this common regulatory backbone can be applied consistently across samples. Context-aware refinement can then be performed at different levels of aggregation, including individual subjects or clinically defined prognostic groups, enabling systematic comparison of regulatory programs across conditions. By fixing the underlying enhancer-gene relationships and quantifying how regulatory activity varies across patients, this approach could support systematic comparison of regulatory architectures in heterogeneous clinical cohorts, without redefining interactions on a per-sample basis. Together, these directions highlight the potential of 3D-SC-EG Profiler as a flexible foundation for studying gene regulation across scales, from shared regulatory principles to context-, patient-, and outcome-specific regulatory programs.

In summary, 3D-SC-EG Profiler introduces a principled and flexible framework for inferring enhancer-target gene regulatory interactions from single-cell chromatin accessibility data by explicitly linking genome structure to regulatory activity. By separating the learning of general enhancer-gene regulatory rules from the resolution of context-specific activity, the framework balances robustness and interpretability with the intrinsic heterogeneity of single-cell data. The integration of multiscale 3D chromatin constraints, together with context-aware refinement and computational efficiency, enables scalable reconstruction of regulatory architectures across complex cellular systems. As single-cell and multi-modal datasets continue to expand in scale and diversity, 3D-SC-EG Profiler provides a foundation for studying how shared regulatory principles are deployed across cell types, conditions, and clinical contexts.

To the best of our knowledge, compared to other algorithms, this framework uniquely allows identifying active regulatory elements and linking them to their target genes, particularly in rare or heterogeneous cell populations.

## ACKNOWLEDGEMENTS

We thank the support provided by the IFOM IT team and IFOM Research Computing and Data Science Unit. We thank Sara Mancinelli (Humanitas Research) for her support in expanding the Hi-C database for HC score computation.

## AUTHORS CONTRIBUTION

G.G performed all analyses and computational methods implementation. G.G, E.S., F.B. and F.F. conceptualized the method. G.G, E.S. and F.F. wrote the manuscript first version, then revised and approved by all authors. E.S., F.B. and F.F. jointly supervised the project.

## SUPPLEMENTARY DATA

Supplementary Data are available at NAR online.

## DATA AVAILABILITY

No new data were generated in this study. The publicly available datasets analysed are listed, with their source repositories and accession codes, in Supplementary Tables 1 and 2. The source code for scripts used for this manuscript, along with documentation and usage examples, are available on GitHub at https://github.com/ifom/3D-SC-EG-Profiler.

## SUPPLEMENTARY DATA

**Supplementary Figure 1.**
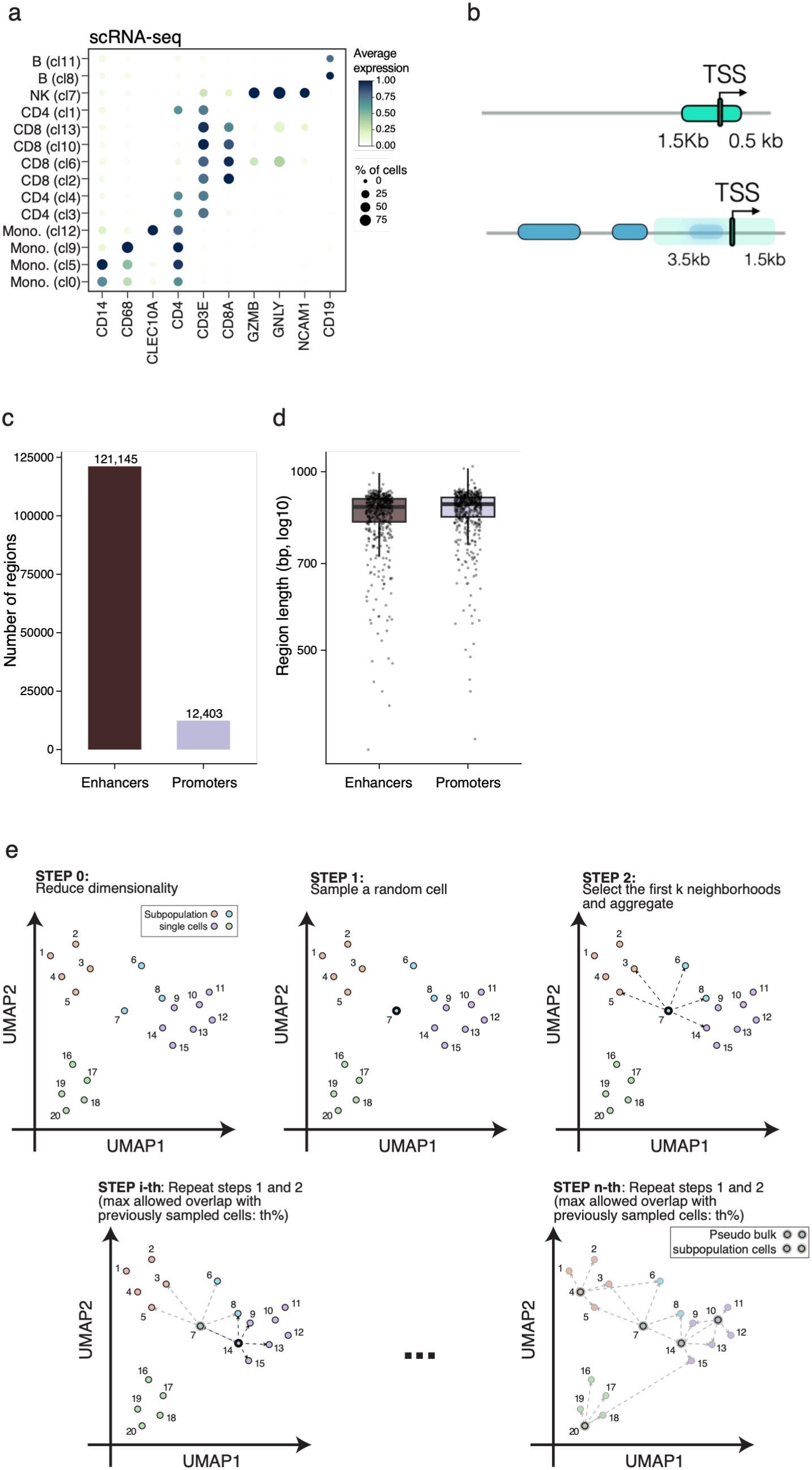
Input data and cell aggregation. **a)** Balloon plot reporting the average expression of selected marker genes (x-axis) in the cells within the 14 clusters previously identified (y-axis). The size of the point shows the percentage of cells expressing the gene. **b)** Cartoon illustrating the strategy for defining Promoter and Enhancer Regions. The promoter regions were defined from scATAC peaks within a window spanning 1.5 kb upstream and 0.5 kb downstream of the annotated transcription start site (TSS). Instead, the enhancer regions were defined from scATAC peaks falling outside the larger window of 3.5 kb upstream and 1.5 kb downstream of the TSS. **c)** Bar plot showing that the number of genomic regions annotated as enhancers (n = 121,145) or promoters (n = 12,403) spans different orders of magnitude. **d)** Violin and overlying box plot reporting size distribution (y-axis) of promoters and enhancers. Each data point in the plots refer to an individual regulatory region. The horizontal line marks the median, the box margins mark the interquartile ranges (IQR), and whiskers extend up to 1.5 IQR. **e)** Cartoon illustrating the scATAC aggregation method. The aggregation starts from UMAP coordinates computed over scATAC peaks read counts based only on promoter and enhancer regions defined as described above. Then we randomly select cells used as centroids to construct a k-nearest neighbors (KNN) graph. The K nearest neighbors are then aggregated by summing read counts. The procedure continues iteratively with other cells as center of the neighbors graph, but skipping centroid cells with high overlap in the set of neighbors, and stopping when cells can’t be aggregated anymore based on the overlap exclusion parameters.

**Supplementary Figure 2.**
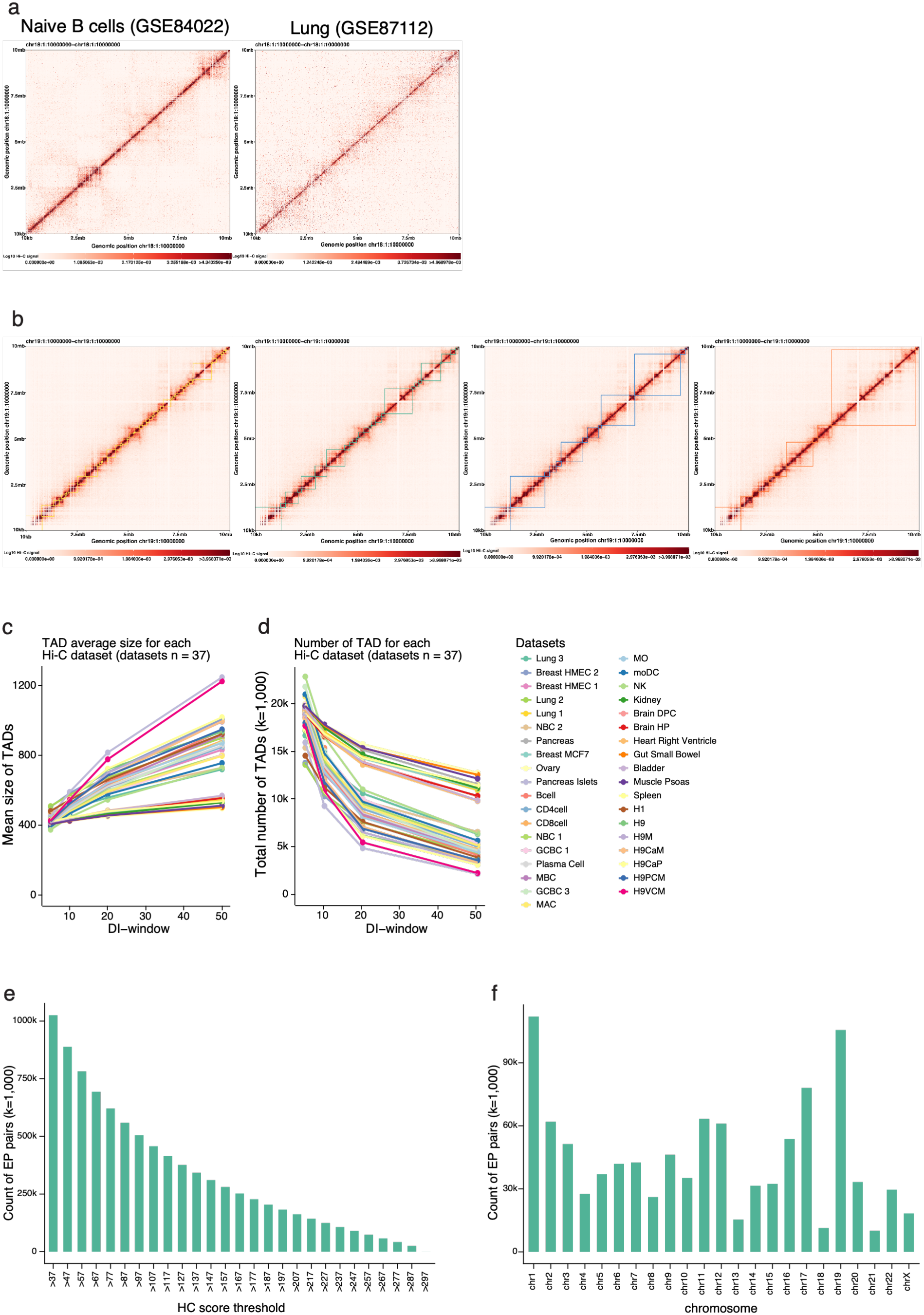
Statistics on TADs and EP pairs. **a)** Hi-C heatmap of two representative datasets [33, 34]. The heatmaps show the contact frequency between genomic regions on chromosome 18. The diagonal elements represent interactions between the same genomic regions, while the off-diagonal elements show interactions between different genomic regions. The colour intensity indicates the frequency of interactions: hotter colours indicate higher interaction frequency and cooler colours lower interaction frequency. **b)** Representative Hi-C contact matrix of chromosome 19 at different DI-windows (5, 10, 20, 50) for one dataset (Pancreatic Islet-SRX4451231 [28]). This panel illustrates how the choice of DI-window affects the resolution and identification of TADs within the Hi-C data. **c)** Mean size of TADs across the reference compendium of Hi-C datasets (n=37). The mean size of TADs increases with the DI window size (5, 10, 20, and 50), indicating that larger DI-windows result in larger TADs being identified. **d)** Total number of TADs across the reference compendium of Hi-C datasets (n=37). The total number of TADs decreases as the DI-window size increases, which is expected as larger DI-windows tend to merge smaller TADs into larger ones. **e)** Bar plot depicting the number of EP pairs at variable Hierarchical Contact (HC) score thresholds (x-axis). **f)** Bar plot showing the number of EP pairs identified for each chromosome.

**Supplementary Figure 3.**
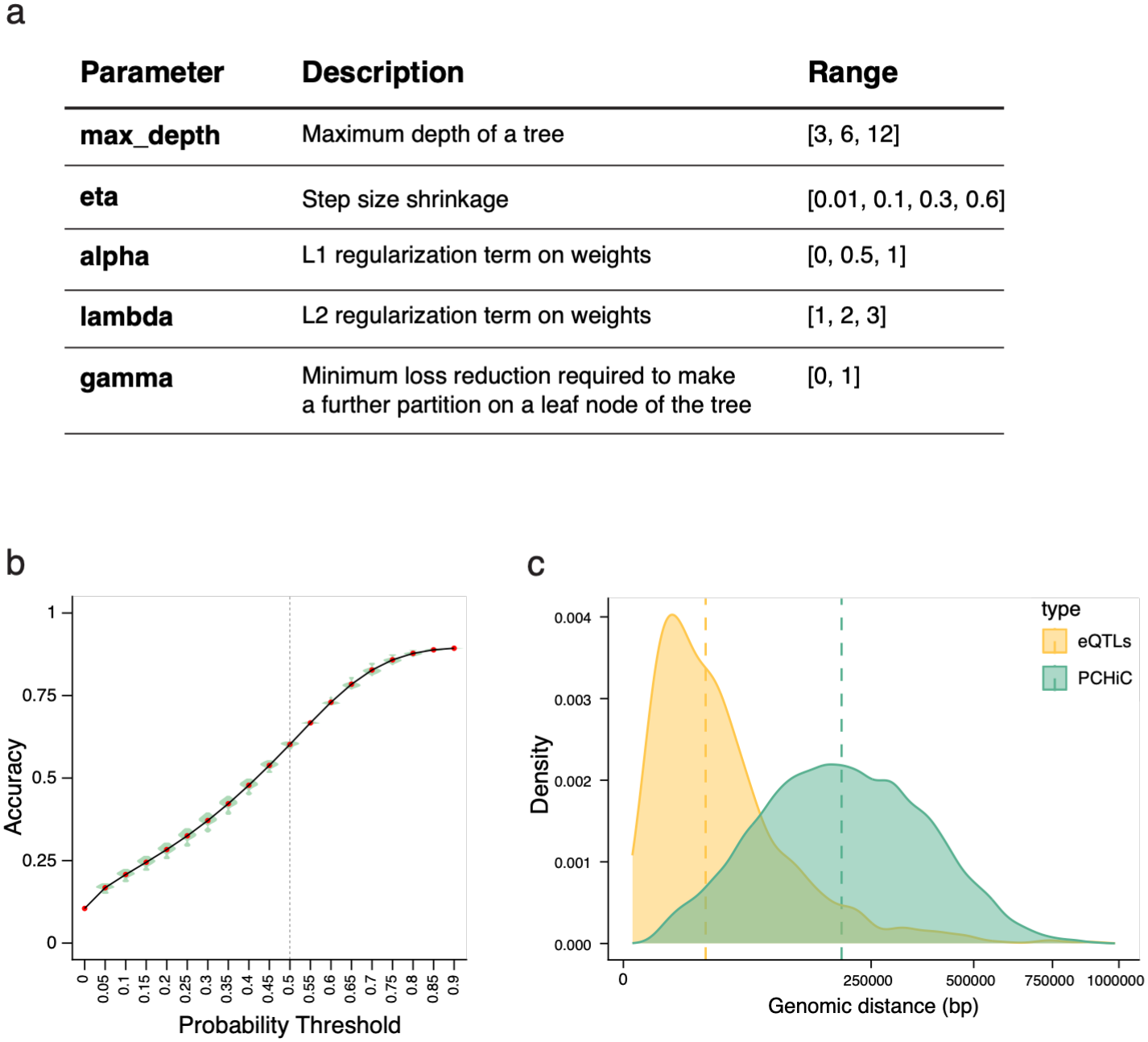
Hyperparameter optimization. **a)** Parameter Tuning for XGBoost Model Training. The schema summarizes the grid search results for hyperparameter tuning of the XGBoost (XGB) model. Each row reports a specific hyperparameter and its associated range of values explored during the tuning process. The parameters include (“max_depth”, “eta”, “alpha”, “lambda”, “gamma”) which were systematically varied to optimize the model’s performance. The grid search was performed to identify the combination of parameters that yielded the best performance based on AUC. This optimization step ensures that the model generalizes well to unseen data and minimizes overfitting. **b)** Relationship between classification accuracy and probability threshold across model predictions. Points represent accuracy values obtained at different probability cutoffs, while the interpolation line illustrates the overall trend. The vertical dashed line indicates the selected probability threshold (th=0.5) used to classify enhancer-promoter pairs as positive interactions in downstream analyses. **c)** Distribution of genomic distances between enhancer and promoter regions in the training datasets derived from eQTL and promoter capture Hi-C (PCHiC) interactions. Density curves illustrate the distinct distance distributions associated with the two datasets, with dashed vertical lines indicating the median genomic distance for each interaction type. eQTL-supported interactions are enriched for shorter-range regulatory interactions, whereas PCHiC interactions span broader genomic distances.

**Supplementary Figure 4.**
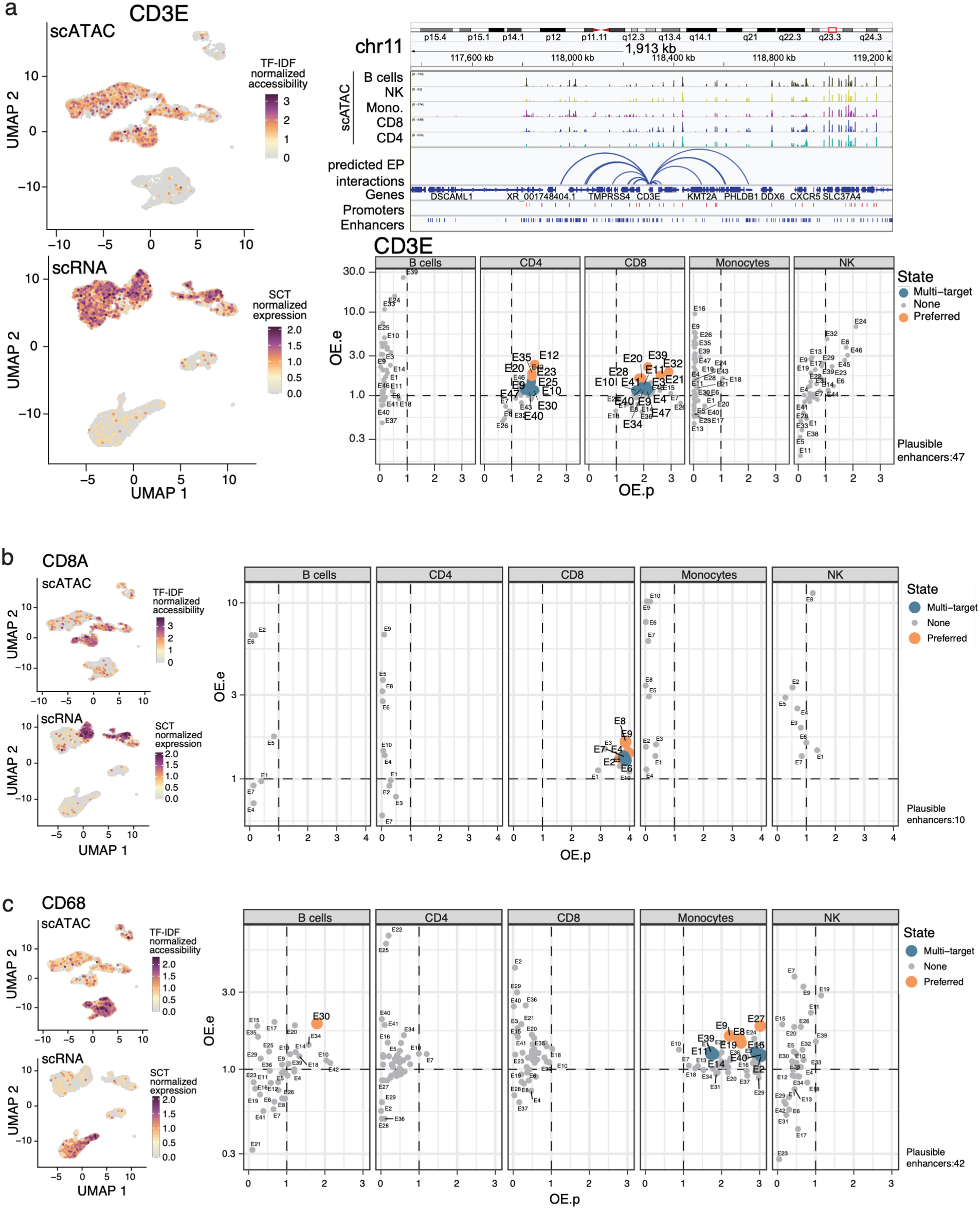
Examples of population-specific annotation of enhancer-promoter interactions across immune marker genes. **a)** Example of population-specific regulatory annotation at the CD3E locus. Left panels show UMAPS for accessibility and expression of CD3E across single cell genomic data. The genome browser view displays chromatin accessibility tracks and candidate regulatory regions surrounding the CD3E locus. Scatter plots report OE.e and OE.p across cell types, revealing enhancer candidates specifically enriched in CD4 and CD8 T cells. **b)** Example of regulatory annotation at the CD8A locus. Left panels show matched scRNA-seq and scATAC-seq UMAP representations highlighting CD8A expression and chromatin accessibility patterns across single cell genomic data. Scatter plots display OE.e versus OE.p values for candidate enhancers associated with the CD8A promoter across B cells, CD4 T cells, CD8 T cells, monocytes, and NK cells. Highlighted enhancer candidates identify regulatory elements preferentially associated with CD8 T-cell activity. **c)** Example of regulatory annotation at the CD68 locus. Matched scRNA-seq and scATAC-seq UMAPs illustrate CD68-associated transcriptional and chromatin accessibility patterns. OE-based enhancer annotation identifies monocyte-associated enhancer candidates linked to CD68 regulation, revealing population-specific myeloid regulatory programs.

**Supplementary Figure 5.**
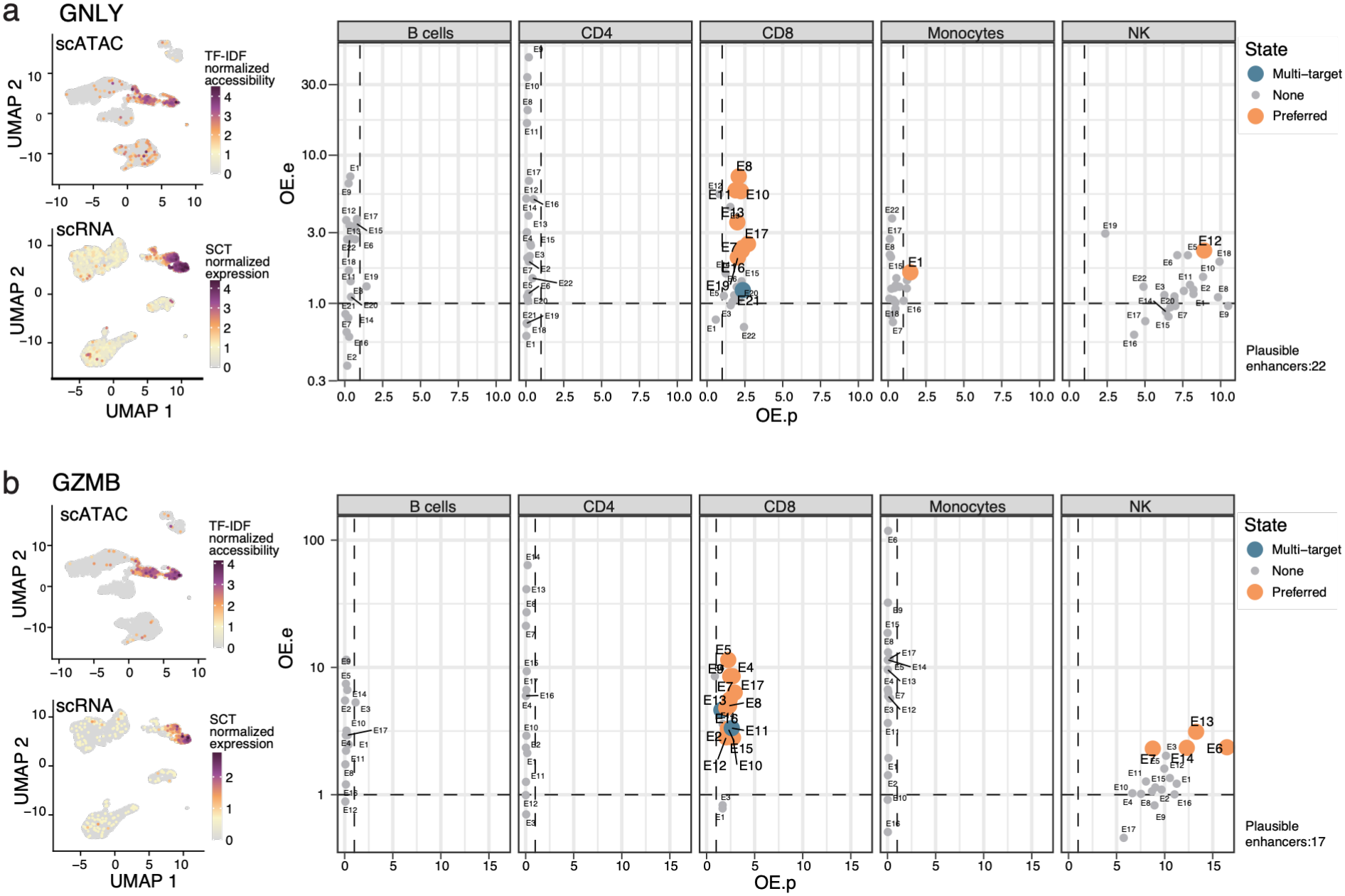
Examples of population-specific annotation of enhancer-promoter interactions in cytotoxic cells. **a)** Example of regulatory annotation at the GNLY locus. Left panels show GNLY expression and accessibility patterns in scRNA-seq and scATAC-seq single cell genomic data. Scatter plots of OE.e versus OE.p identify enhancer candidates enriched in cytotoxic lymphocyte populations, particularly CD8 and NK cells, consistent with lineage-specific regulation of cytotoxic programs. **b)** Example of regulatory annotation at the GZMB locus. Matched scRNA-seq and scATAC-seq UMAPs show strong enrichment of GZMB-associated programs within cytotoxic immune populations. Scatter plots identify enhancer candidates preferentially associated with NK cells and cytotoxic CD8 T-cell populations, highlighting regulatory programs linked to effector immune states.

**Supplementary Figure 6.**
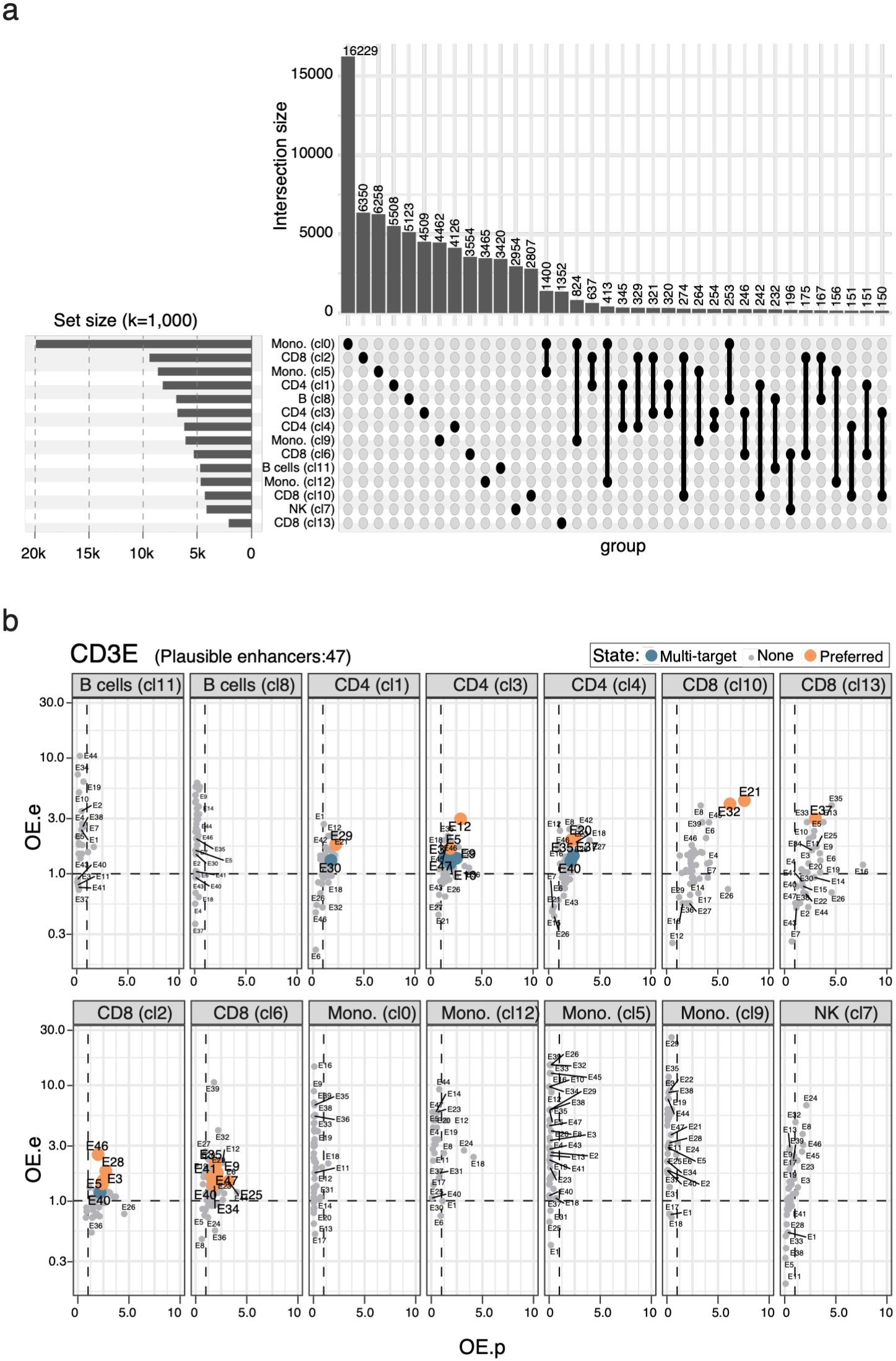
Subpopulation-specific annotation of enhancer-promoter interactions. **a)** UpSetR plot summarizing the overlap of plausible enhancer-promoter interactions across cell sub-populations. Vertical bars indicate the number of interactions identified within individual subclusters or shared across combinations of subclusters (as marked in the dot and line diagram below), while horizontal bars show the total number of plausible interactions detected per subcluster. The analysis highlights both shared and highly specific regulatory interaction programs across immune cell sub-types. **b)** OE-based annotation of candidate enhancers associated with the CD3E promoter across immune cells subclusters. Scatter plots display OE.e versus OE.p values for plausible enhancers across B-cell, CD4 T-cell, CD8 T-cell, monocyte, and NK subclusters. Distinct enhancer enrichment patterns identify subcluster-specific regulatory programs associated with CD3E activity, particularly within CD4 and CD8 T-cell states.

**Supplementary Figure 7.**
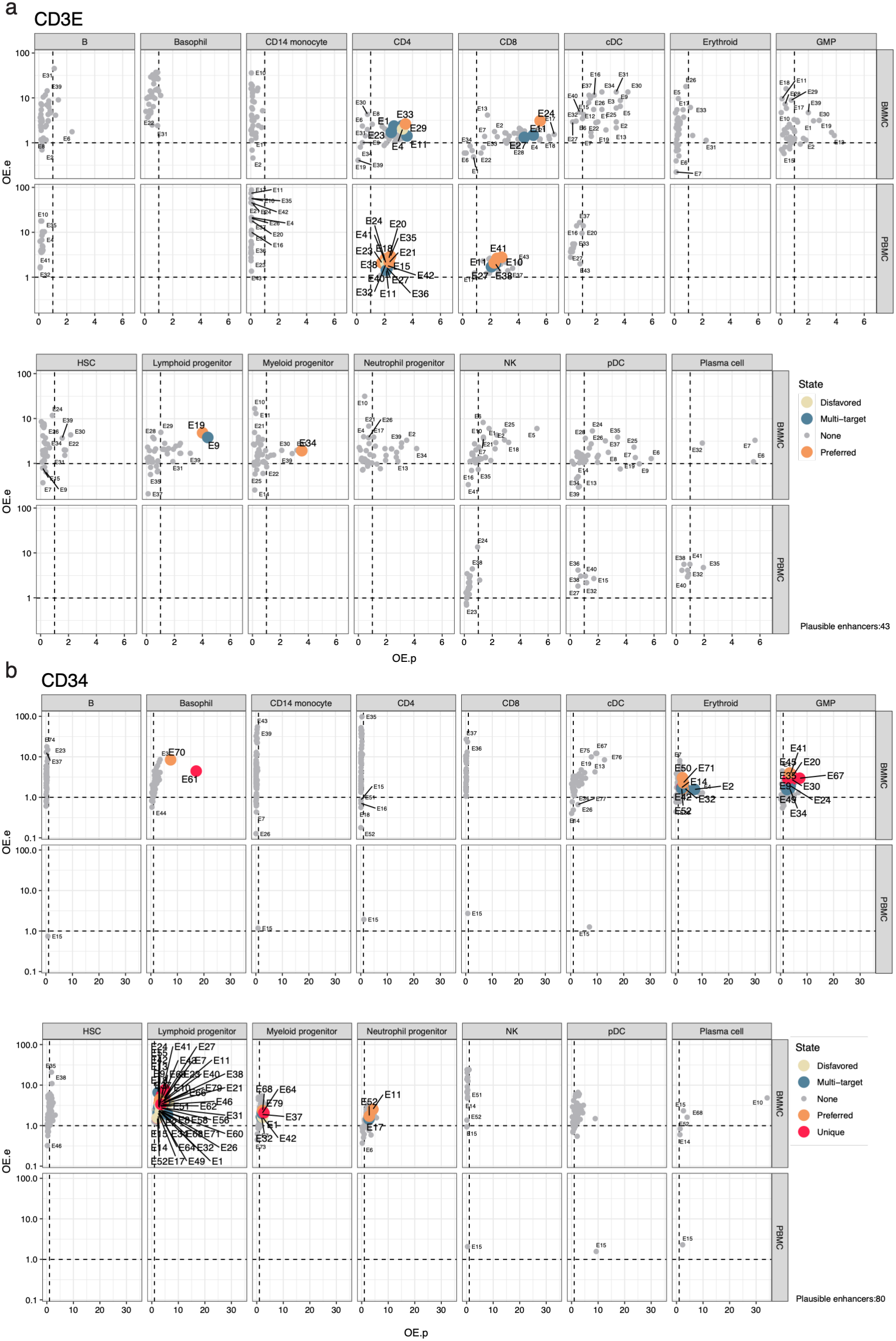
Examples of subpopulation-specific annotation of enhancer-promoter interactions in BMMC and PBMC paired datasets. **a-b)** Population-specific regulatory states of predicted enhancer-gene interactions for the CD3E (A) and CD34 (**b**) loci across BMMC and PBMC validation datasets. Each point represents a plausible enhancer associated with the target gene and is positioned according to enhancer over-enrichment (OE.e) and gene over-enrichment (OE.p) within a given cell population. Dashed lines indicate the enrichment threshold (OE = 1). Enhancers are colored according to their inferred regulatory state (Preferred, Multi-target, Unique, or Disfavored). The plots reveal distinct regulatory architectures across hematopoietic populations, with CD3E-associated enhancers preferentially enriched in T-cell populations and CD34-associated enhancers predominantly enriched in hematopoietic stem and progenitor compartments.

**Supplementary Figure 8.**
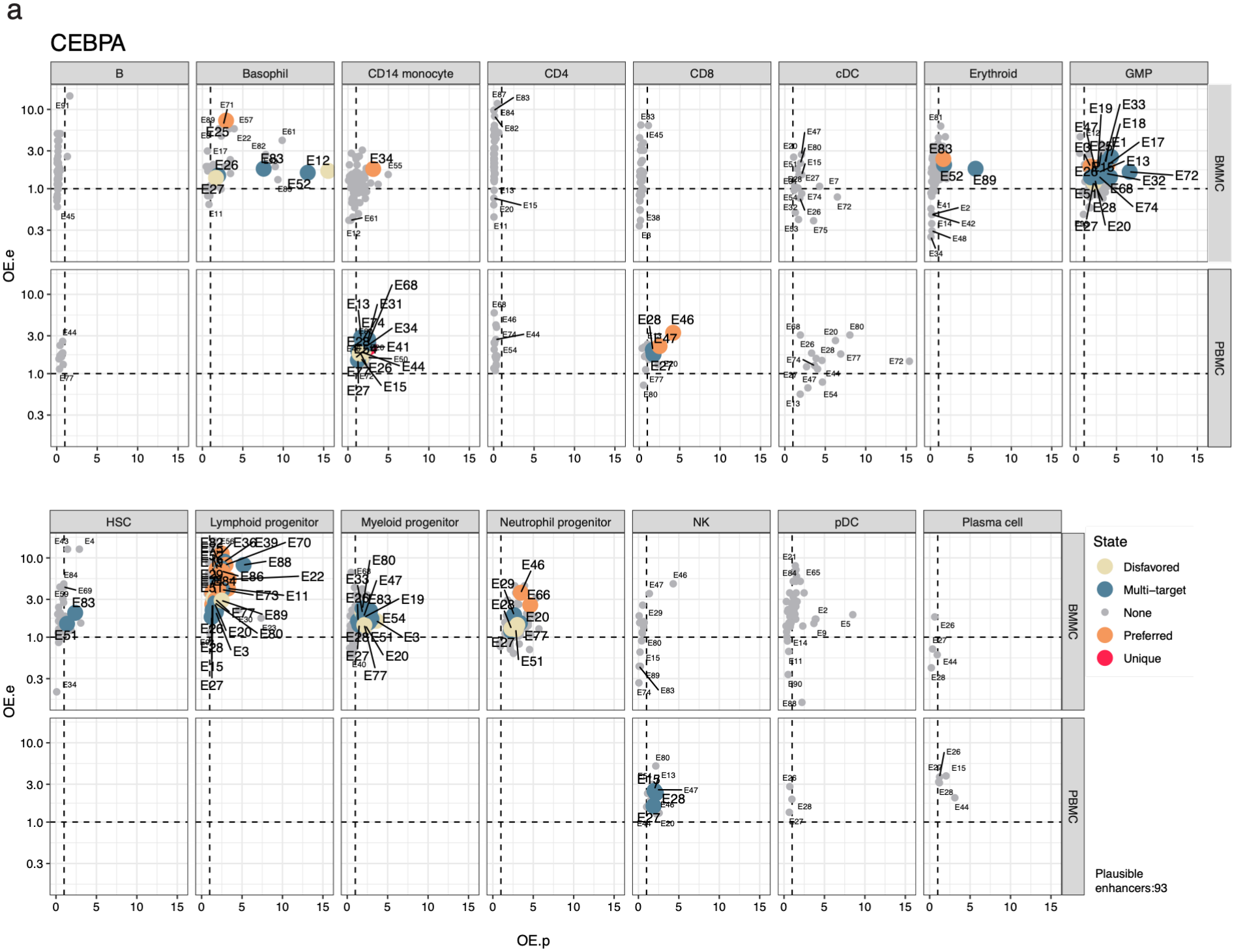
Subpopulation-specific annotation of enhancer-promoter interactions in BMMC and PBMC paired datasets at CEBPA locus. **a)** Population-specific regulatory states of predicted enhancer-gene interactions associated with the CEBPA locus across BMMC and PBMC validation datasets. Each point represents a plausible enhancer linked to CEBPA and is positioned according to enhancer over-enrichment (OE.e) and gene over-enrichment (OE.p) within a given cell population. Dashed lines indicate the enrichment threshold (OE = 1). Enhancers are colored according to their inferred regulatory state (Preferred, Multi-target, Unique, or Disfavored). Consistent with the established role of CEBPA in myeloid differentiation, preferred and multi-target enhancers are predominantly enriched in hematopoietic stem and progenitor populations, as well as myeloid-lineage cells, while little or no regulatory activity is observed in lymphoid populations.

